# Mirror-Image Synthetic DNA Helical Fibers for Chiroptical and Enantioselective Catalytic Applications

**DOI:** 10.64898/2026.12.06.771680

**Authors:** Shijun Xu, Xinghua Chen, Wei Sun, Daniel Harries, Shiyan Xiao, Itamar Willner, Fujian Huang, Fan Xia

## Abstract

Chiral organic polymers or inorganic frameworks emulating the chiral nature and chirality transfer features of fibrillar biopolymer matrices attracted substantial research efforts. Here we report on the Mg^2+^-induced self-assembly of 20-nt D- and L-polyadenine (pA_20_) with cyanuric acid (CA) into left-handed (M-helical) CA/D-pA_20_ and right-handed (P-helical) CA/L-pA_20_ fibers, respectively. The Mg^2+^-assisted assembly of the M- and P-helical fibers is supported by all-atom molecular dynamics (MD) simulations and experimentally validated by scanning electron microscopy (SEM) imaging and circularly dichroism (CD) measurements. Intercalation of the Hoechst 33258 dye (H-33258) into the M- and P-helical fibers leads to fiber-dictated chirality transfer to the achiral dye, reflected by CD spectra and circularly polarized luminescence (CPL) of the intercalated H-33258. Moreover, tethering of hemin/G-quadruplex or Cu^2+^/bipyridine catalytic units to the M- and P-helical fibers demonstrates enantioselective catalytic oxidation of L- and D-DOPA to dopachrome. The chiral optical properties and the enantioselective catalytic functions of the functionalized mirror-image helical fibers are modulated by varying the ratios of D-pA_20_ to L-pA_20_ comprising the helical fibers. In addition, by tethering palindromic self-complementary sequences to the D-pA_20_ or L-pA_20_, the self-assembled parent M- or P-helical fibers undergo tether-driven, secondary intertwining into the respective supercoiled structures, where the M-helical fibers further intertwine into secondary, helicity-inverted P-helical supercoiled structures, whereas the P-helical fibers intertwine into secondary M-helical architectures.

## Introduction

Nanofibrillar biopolymer materials composed of self-assembled supramolecular repetitive building units, play fundamental roles in living systems by providing structural supports, mediating cellular adhesion and interactions, and regulating diverse biochemical and mechanical signaling^1–2^. Beyond these functions, the chiral nature of biomaterials enables chirality transfer processes, allowing the hierarchical assembly of biomolecular architectures, stereospecific molecular recognition, and highly selective biocatalysis that support numerous cellular functions^3–4^. Not surprisingly, substantial research efforts have been directed toward the development of synthetic superstructure systems that emulate these hierarchical chiral features, leveraging chirality transfer to programmed supramolecular organization and functional diversity^5–6^.

Inspired by nature, the synthesis of chiral materials with different compositions, sizes and shapes, exhibiting mirror-image dissymmetric superstructures, has attracted growing interest for chiroptical and biomedical applications^7–8^. Moreover, the chirality associated with fibrillar structures and the chirality transfer phenomena occurring within these frameworks have gained broad scientific interest due to their potential applications for chiroptical sensing and enantioselective catalysis. Right-/left-handed helical fibers were assembled by oligomerization of R-/S-peptide subunits, or by stacking of star-like poly(acrylic acid)-block-polystyrene (PAA-b-PS) with R-/S-mandelic acid through hydrogen bonding interactions, demonstrating strong chiroptical properties^9^. Also, the incorporation of iron oxide particles into right-/left-handed helical nanoribbons enables chiroselective oxidation of L-/D-DOPA^10^.

Nevertheless, further development of bioinspired chiral frameworks exhibiting diverse shapes and structural dimensions requires the introduction of versatile construction principles and advanced material platforms. The information encoded in the base sequence of nucleic acids^11^ and the advances in DNA nanotechnology^12^ offer a rich toolbox of structural and functional motifs to construct supramolecular DNA structures. Specific base pairing^13^, triplex formation^14^, metal ion-^15^ or pH-responsive^16^ secondary DNA motifs (e.g., G-quadruplex or i-motif) and the availability of programmable functional subunits, such as toehold-modified three- or four-way junction subunits^17–18^, provide versatile means for autonomous oligomerization of synthetic DNA building units into supramolecular one-dimensional (1D) biopolymer chains, or two-/three-dimensional (2D/3D) nanostructures^12, 19^. In addition, dynamic reaction paradigms, such as the rolling circle amplification (RCA)^20^, the hybridization chain reaction (HCR)^21^, the catalytic hairpin assembly (CHA)^22^ or the transcription machineries^23^ enable the synthesis of pre-engineered, programmable, chain-like, tubular or fibrillar structures^24–25^. Moreover, the development of DNA origami allowing the designed assembly of complex supramolecular structures through the dictated folding of a viral DNA with pre-engineered “staple” DNA strands, and the subsequent interbridging of the origami subunits into mega-constituent nanostructures introduced innovative dimensions to DNA nanotechnology by synthesizing elusive structures, particularly chiral DNA systems^26–27^. Primary efforts in the construction of DNA-based chiral materials employed the asymmetric tethering of different sized^28^ or different composite^29^ plasmonic nanoparticles to DNA frameworks demonstrating chiroptical properties. Further studies implemented the structural engineering flexibility embedded in the DNA nanostructures to assemble “giant” supramolecular chiral DNA frameworks. These included the folding of DNA origami into crosslinked double-helices exhibiting dictated twisted handedness. Alternatively, introduction or deletion of single base pair in polymerized origami frameworks introduced localized bending and twisting of the origami into helical ribbons^30–31^ or introduction of a programmable origami tile-design of DNA bricks that leading to chiral DNA tubes of tunable diameters^32–33^. Moreover, the assembly of DNA nanosprings revealing right-/left-tunable chirality through controlled inner-module bending and inter-module matching of oligomerized origami DNA subunits was demonstrated^34^.

The low-molecular-weight, ligand-assisted, self-assembly of supramolecular synthetic DNA nanostructures is a versatile paradigm to assemble allosterically stabilized DNA catalysts, to switch DNA frameworks, to trigger dynamic DNA machineries and to operate sensing platforms and therapeutic circuits. A significant scientific accomplishment of ligand-assisted assembly of DNA supramolecular nanostructures included the cyanuric acid (CA)-assisted assembly of polyadenine (pA) chains into CA/pA triplex fibers^35^. The photomodulated pH-induced dissipative formation and dissociation of CA/pA fibers was demonstrated^36^, and the phase-separation of CA/pA coacervates provided the basis for designing microcompartmentalized coacervate protocell systems^37^. Nevertheless, the translation of the CA/pA fibrillation process into chiral assemblies revealing chirality transfer capacities, particularly chiroselective catalysis is unprecedented. In fact, extensive efforts involving chiral DNA structures made use of the pre-engineered native D-DNA (D-deoxyribose) strands as building elements. Substantial recent research activities implemented, however, non-native synthetic L-DNA (L-deoxyribose) strands. These efforts examined the effects of translation of D-nucleoside to L-nucleoside sequence on the specific recognition (aptamer) or catalytic (DNAzyme) efficacies of the DNA strands^38^. In addition, the resistance of synthetic L-DNA structures toward enzymatic digestion was suggested as versatile mechanism to stabilize the non-native strands within cell imaging^39^ or intracellular sensing platforms^40^, to protect DNA carriers employed for drug delivery^41^, and to enhance therapeutic efficacies^42–43^. Nevertheless, the translation of chiral D-DNA frameworks into mirror-image L-DNA structures is scarce^44^ and the effects of nucleoside translation on the chirality transfer functions of the frameworks is unprecedented. Thus, the availability of pre-designed L-DNA strands introduces new dimensions to the area of chiral DNA nanotechnology, as it enables the construction of mirror-image L-DNA nanostructures to traditional D-DNA assemblies. Here we wish to report on the self-assembly of left- (M-) and right-handed (P-) helical fibers from 20-nt D-pA (D-pA_20_) and 20-nt L-pA (L-pA_20_), respectively, upon annealing in the presence of CA and Mg^2+^. Integration of an achiral Hoechst 33258 (H-33258) fluorophore into the M- and P-helices results in the chirality transfer to the H-33258, as evidenced by circularly polarized luminescence (CPL) of the fluorophore. In addition, modification of the D- and L-pA_20_ strands with G-rich sequence tethers or bipyridine (bpy) units enables the assembly of hemin/G-quadruplex or Cu^2+^/bpy-functionalized M- and P-helical fibers, exhibiting chiral fiber-induced chirality transfer to the tethered catalytic units, reflected by the enantioselective oxidation of L- and D-DOPA. These results introduce catalytic unit-modified helical DNA fibers as enantioselective catalytic frameworks (for other conceptual methods to develop chiroselective nanozymes, see ref. ^45–46^). Moreover, extension of the D- and L-pA_20_ strands with barcode tethers including palindromic (AT)_2_, leads to the M- and P-helical fibers undergoing a secondary dynamic assembly, where M-helical barcode-tethered fibers are intertwined into a secondary, helicity-inverted, P-helical palindromic barcode-crosslinked superhelices, and the P-helical barcode-tethered fibers self-assemble into intertwined, helicity-inverted, M-helical secondary structures crosslinked by the palindromic tethers. By introducing photocleavable caging units between the pA_20_ chains and the crosslinking elements, photocleavage of the crosslinking units upon photo irradiation proceeds, resulting in the separation of the intertwined superstructures into the parent M- and P-helical fibers.

### Synthesis of chiral DNA helical fibers

Previous studies demonstrated that CA-stabilized pA triplex chains undergo inter-triplex aggregation to form topologically non-defined fibers^35–36^. We find, however, that annealing of D-pA_20_ and L-pA_20_ chains at 95℃, in the presence of CA and Mg^2+^, leads upon gradual cooling to the assembly of M-helical CA/D-pA_20_ and P-helical CA/L-pA_20_ DNA fibers, respectively (Figure 1A). Assembly of the M- and P-helical fibers is attributed to the primary formation of CA/D-pA_20_ and CA/L-pA_20_ triplex chains that dictate Mg^2+^-induced inter-chain oligomerization to polymeric M- or P-helical fibers (for mechanistic aspects related to the polymerization of the CA/pA_20_ triplex chains into the M- and P-helical fibers, *vide infra*). Figure 1B depicts the scanning electron microscopy (SEM) images of the M-helical fibers generated by the interaction of D-pA_20_ with CA in the presence of Mg^2+^, whereas Figure 1C presents the SEM images of the P-helical fibers formed upon interaction of L-pA_20_ with CA in the presence of Mg^2+^. Clear opposite helical chiralities of the supramolecular M- and P-helical fibers are observed. The opposite helical chiralities of the fibers are further supported by the respective circular dichroism (CD) spectra of the fibers, Figure 1D, and the derived dissymmetry factor (g_CD_) associated with the M- and P-helical fibers, Figure S1. The CD spectra reveal pronounced CD bands in the region of 245-288 nm. The yield of the resulting M- or P-helical fibers was >95%. In addition, the temporal evolution of the M- and P-helical CA/pA_20_ fibers upon the annealing process were followed by the temporal CD spectra, Figure S2. Furthermore, we find that the helicity of the resulting fibers is affected by the pH (Figure S3), the cooling rate assembling the fibers (Figure S4) and the concentration of Mg^2+^ inducing the formation of the helical fibers (Figure S5). (We also find that the length of the pA chain affects the helical structure of the resulting M- and P-helical CA/pA_20_ fibers, see Figure S6 and accompanying discussion. Accordingly, all helical CA/pA_20_ structures described in the study include pA_20_ chains.) Moreover, the helicity of the resulting fibers can be modulated by mixing D-pA_20_ and L-pA_20_ building units. Figure 1E depicts the SEM images of the fibers with different composition ratios of D-pA_20_ and L-pA_20_. The screw angle of the helical fibers between the helical direction and the plane perpendicular to the fiber axis (α) derived from the SEM images are presented in Figure 1F. Increasing the percentage of L-pA_20_ in the D-pA_20_ and L-pA_20_ mixture decreases the helicity of the resulting M-helical fibers, reflected by the increased screw angle of the helical fibers and the decrease of the positive CD intensity of the M-helical fibers (Figure 1G, S7), and at a 1:1 ratio of the D-pA_20_ to L-pA_20_, the CD band of the racemic fibers is depleted. Further increase in the L-pA_20_ content relative to D-pA_20_ progressively decreases the screw angle of the helical fibers in the mirror direction, consistent with a gradual enhancement of the negative CD intensity associated with the P-helical assemblies, Figure 1E-1G.

**Figure 1.**
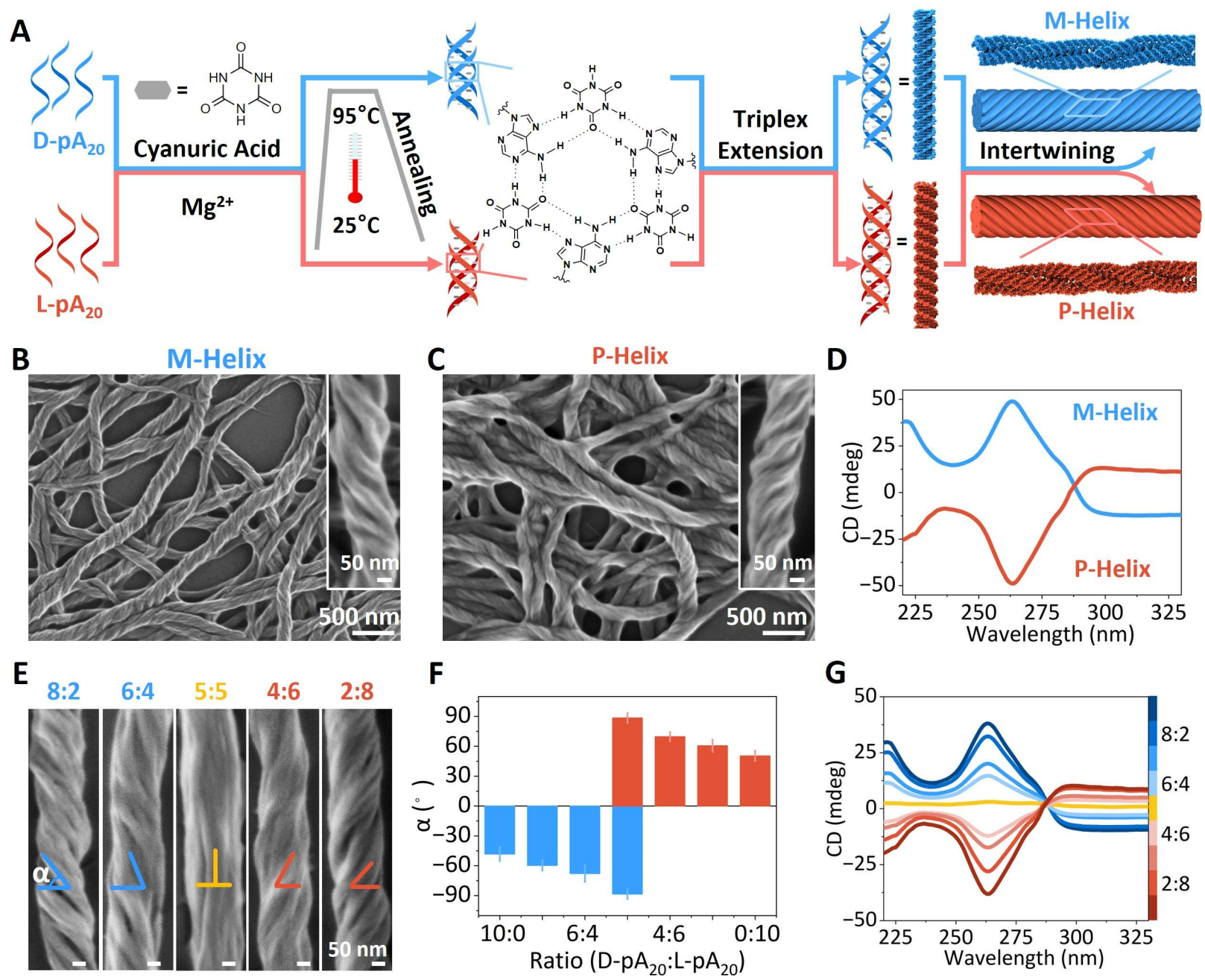
(A) Schematic assembly of M-helical CA/D-pA_20_ fibers and P-helical CA/L-pA_20_ fibers through annealing D-pA_20_ and L-pA_20_, respectively, in the presence of CA and Mg^2+^. The primary formed right-handed CA/D-pA_20_ triplex filaments or the left-handed CA/L-pA_20_ triplex filaments undergo Mg^2+^-assisted intertwining into M- or P-helical fibers (for the mechanism of transition of the right-handed filaments into M-helical fibers and of the left-handed filaments into P-helical fibers, see text). (B) SEM images of the M-helical CA/D-pA_20_ fibers. (C) SEM images of the P-helical CA/L-pA_20_ fibers. (D) CD spectra corresponding to the M- and P-helical fibers. (E) SEM images of fibers composed of CA-stabilized D-pA_20_ and L-pA_20_ constituents at different ratios. (F) Screw angles (α) of fibers composed of variable constitutional compositions of CA-stabilized D-pA_20_ and L-pA_20_. (G) CD spectra corresponding to fibers consisting of variable constitutional ratios of CA-stabilized D-pA_20_ to L-pA_20_.

To account for the Mg^2+^-induced assembly of the right-handed CA/D-pA_160_ triplexes into left-handed, M-helical fibers or of the left-handed CA/L-pA_160_ triplexes into right-handed, P-helical fibers, we applied all-atom molecular dynamics (MD) simulations, Figure 2. In these simulations, helical triplex filaments consisting of CA/D-pA_160_ or CA/L-pA_160_ were initially positioned in parallel configurations at inter-triplex separation of 30 Å. The parallel triplex configurations were subjected to variable concentrations of Mg^2+^ and the time-dependent dynamic temporal reconfiguration of the assemblies into stabilized structures were followed. We find that at Mg^2+^ concentration higher than 100 mM, the neighboring triplexes consisting of right-handed CA/D-pA_160_ reconfigure into left-handed, M-stabilized supramolecular fibers, whereas the left-handed CA/L-pA_160_ triplexes reconfigure into right-handed, P-stabilized fibers, Figure S8. Figure 2A, Panel I exemplifies the temporal dynamic reconfiguration of three parallel right-handed CA/D-pA_160_ triplexes into the left-handed, M-helical fibers, whereas Figure 2A, Panel II depicts the temporal dynamic reconfiguration of three left-handed CA/L-pA_160_ triplexes into the right-handed, P-stabilized supramolecular fibers. The figures depict snapshots at 0, 2, 5, 10, 20 and 50 ns of the simulation process, illustrating the progressive intertwining of the initial parallel triplexes into the respective helical fibers (the complete dynamic reconfiguration of the triplexes are displayed in Movie 1 and Movie 2, supporting information). These helical intertwining patterns of the parallel triplex filaments are independent of the number of parallel triplex constituents and are observed upon intertwining 2, 3, 4 and 5 triplexes forming the respective helical fibers, Figure 2B, Panel I. Nevertheless, the simulations indicate that some structural features of the helical fibers are affected by the number of filaments comprising the resulting fibers. While the radius of the resulting helical fibers increases with the number of intertwining triplexes, the pitch values associated with the fibers are not affected by the number of interacting triplexes, yet the screw angles characterizing these fibers decreases with the number of triplexes assembling the fibers, Figure 2B, Panel II. The thermodynamic driving force controlling the relationship between the handedness of the initial parallel triplexes and the helicity of the resulting intertwined fibers could furthermore be quantitively assessed by simulations designed to evaluate the free energy changes upon regular intertwining of the parallel triplexes into the respective helical fibers, Figure 2C. In these simulations, the free energy changes upon twisting the parallel right-handed CA/D-pA triplexes along the reaction coordinate (interaxial angle, *θ*) was quantitatively evaluated, Figure 2C, Panel I. We find that twisting the parallel right-handed triplex configuration from the metastable *θ* = 0° state favored left-handed configuration that is lower in free energy by 3.0 kcal mol^−1^ relative to the *θ* = 0° state (accompanied by a barrier of ca. 0.8 kcal mol^−1^ between the two states). Similarly, twisting the left-handed CA/L-pA parallel triplexes from the metastable *θ* = 0° configuration generated a right-handed energy-stabilized fiber, Figure 2C, Panel II. These results imply that the intimate interactions between the handedness of the triplex filaments dictate the helicity inversion in fibers. Indeed, we speculated that enhanced Mg^2+^ ion/phosphate electrostatic interactions in the intertwined CA/pA frameworks provide the driving force for the helicity inversion process. This suggestion is consistent with simulated residence time (lifetime) of Mg^2+^ in vicinity to the phosphate ligands in the intertwined triplex structures, as compared to that in the parallel triplex configurations, Figure 2D. In fact, a similar complexity associated with helicity inversion was previously addressed theoretically for B-DNA structures^47–48^.

**Figure 2.**
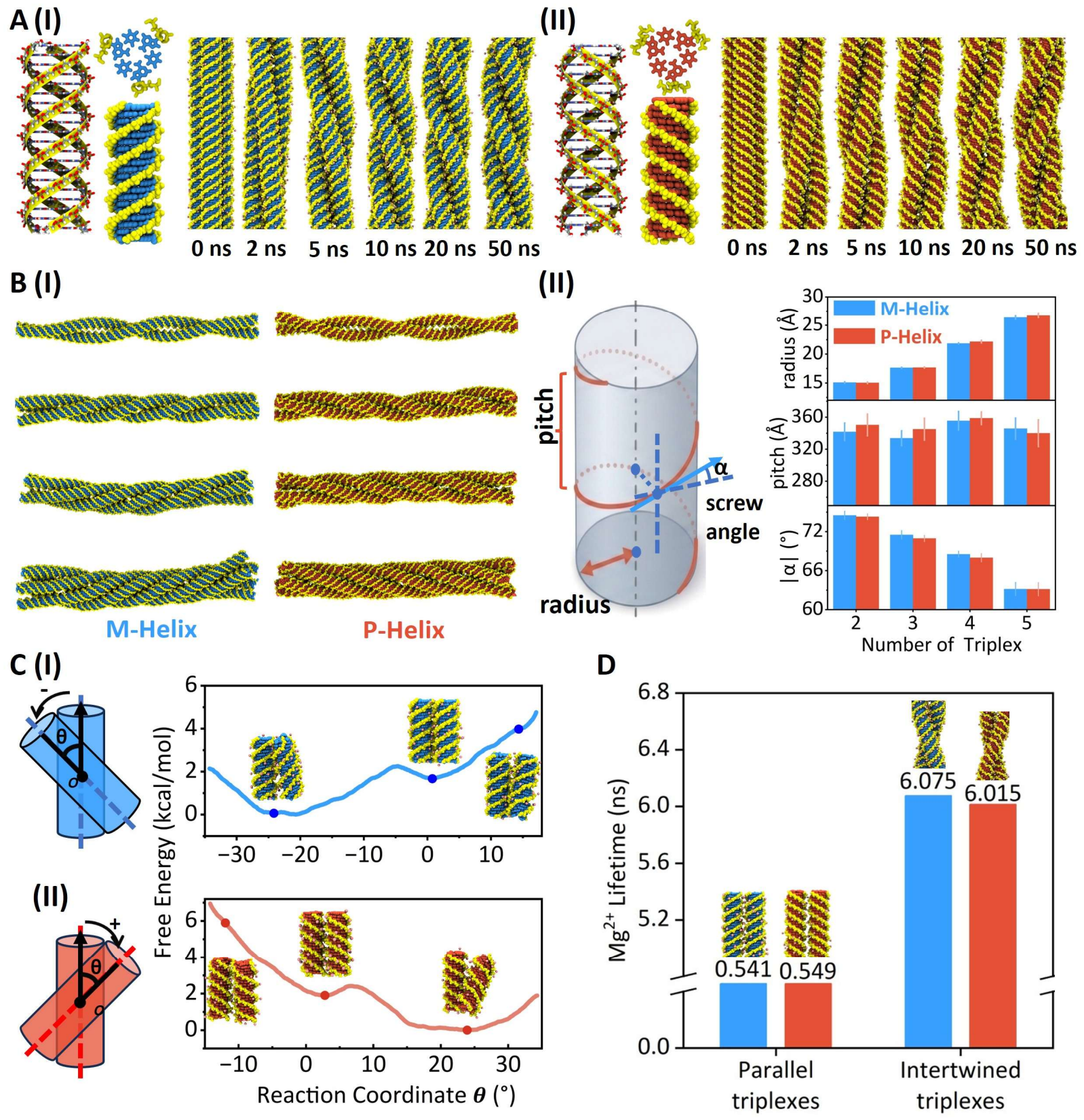
Mechanism and thermodynamics associated with Mg^2+^-induced assembly of M-helical CA/D-pA and P-helical CA/L-pA fibers. (A) Atomic representations (side and top views) of the right-handed CA/D-pA_160_ (left, I) and left-handed CA/L-pA_160_ triplexes (left, II) and the time evolution of their assembly into the respective M-helical CA/D-pA (right, I) and P-helical CA/L-pA fibers (right, II). (B) Panel I: side views of the M-helical CA/D-pA and P-helical CA/L-pA fibers consisting of 2, 3, 4 and 5 CA/pA_160_ triplexes. Panel II: the helical parameters of the M-helical CA/D-pA and P-helical CA/L-pA fibers, including the helical radius, pitch, and screw angle (α). (C) Free-energy profiles for the rotation of two right-handed CA/D-pA (I) and two left-handed CA/L-pA triplexes (II). The reaction coordinate used for umbrella sampling is shown on the left side of each panel. (D) Residence time (lifetime) of Mg^2+^ in vicinity phosphate ligand in intertwined triplex structures, as compared to parallel triplex configurations (for probability density distributions of Mg^2+^ in single helical triplex filaments and residence time of Mg^2+^ in vicinity of phosphate ligand, see Figure **S9** and Figure **S10**).

### Chiroptical property of the M- and P-helical fibers

The M- and P-helical fibers exhibit chirality transfer functions in the resulting fiber assemblies. Intercalation of the achiral H-33258 dye into the helical fibers results in chirality transfer phenomena reflected by the emergent chiroptical properties of the intercalated achiral units, Figure 3A. The SEM images of the H-33258-associated M- and P-helical fibers are displayed in Figure 3B, indicating that the intercalation of the H-33258 ligand into the fibers has no effect on the helicity of the fibers (see Figure S11 for lower-magnification SEM images). The chirality transfer phenomena are reflected by the CD spectra (Figure 3C) and the derived g_CD_ (Figure S12) of the supramolecular complexes consisting of H-33258-associated M- and P-helical fibers. While the H-33258-associated M-helical fibers reveal an intense positive CD band in the 250-310 nm domain corresponding to the M-helical fibers and a CD band in the 325-420 nm region corresponding to the intercalated H-33258 achiral ligand, the H-33258-associated P-helical fibers reveal mirror-image CD bands, consistent with the opposite helicity of the respective fibers. Moreover, the chirality transfer feature of the helical fibers to the associated achiral units can be modulated by the helical fibers with varying degrees of chirality arising from different L-/D-pA_20_ compositions, reflected by the modulated CD band of H-33258, Figure S13. As the M-helical fibers are enriched with the L-pA_20_ constituent, the CD intensities of H-33258 decrease and at a D-pA_20_:L-pA_20_ ratio of 1:1, the CD band is fully depleted. Furthermore, the chirality transfer properties of the chiral fibers are demonstrated by the CPL features of the H-33258-intercalated M- and P-helical fibers. H-33258 intercalated into the M- and P-helical fibers exhibits comparable fluorescence intensities (Figure S14), providing a basis for subsequent CPL characterization. Figure 3D depicts the CPL spectra and Figure 3E presents the dissymmetry factor (g_lum_) of the H-33258-intercalated M- or P-helical fibers. Indeed, the chiral environment of the helical fibers induces chirality transfer, giving rise to mirror-image CPL signals of the fiber-associated achiral ligand with a relatively high |g_lum_| value of ca. 2×10^-2^ at 500 nm.

**Figure 3.**
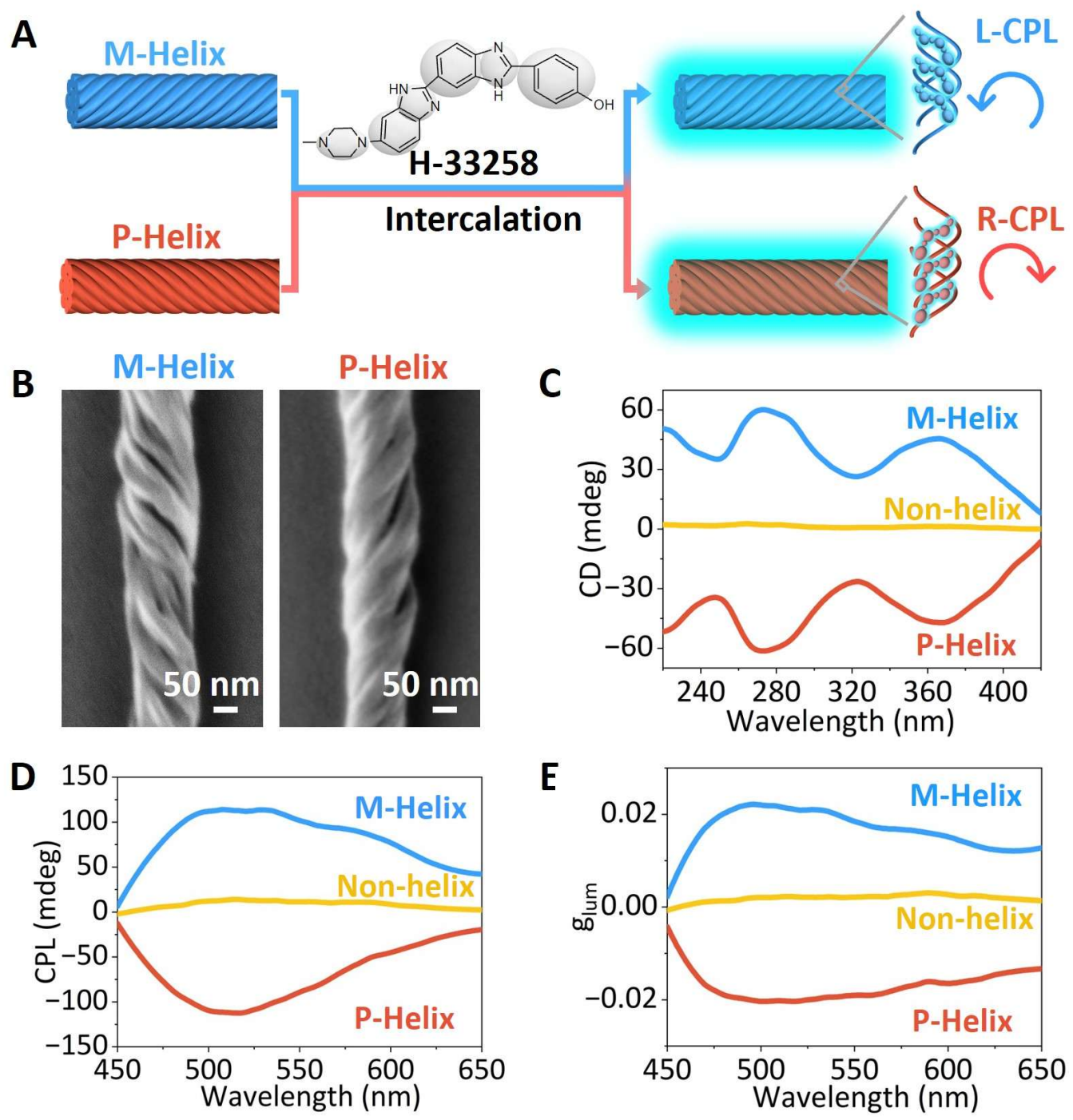
(A) Schematic chirality transfer-induced CPL of Hoechst 33258 (H-33258) intercalated in M-helical CA/D-pA_20_ fibers and P-helical CA/L-pA_20_ fibers. (B) SEM images corresponding to H-33258-intercalated M- and P-helical fibers. (C) CD spectra, (D) CPL spectra and (E) g_lum_ CD spectra corresponding to the H-33258-intercalated M-helical CA/D-pA_20_ fibers, the H-33258-intercalated P-helical CA/L-pA_20_ fibers and control system consisting of H-33258-intercalated non-helical fibers composed of CA-stabilized D-pA_20_ and L-pA_20_ at a ratio of 1:1.

### Chiroselective catalysis induced by the helical fibers

In addition, functionalization of the helical CA/pA_20_ fibers with auxiliary pre-designed tethers for sequestered programmable catalytic functions is feasible. This is exemplified with the synthesis of hemin/G-quadruplex- or Cu^2+^/bpy-modified M- and P-helical CA/pA_20_ fibers for the enantioselective catalytic oxidation of L- and D-DOPA to dopachrome. Hemin/G-quadruplex is a versatile horseradish peroxidase mimicking DNAzyme that has been implemented as a catalyst driving diverse chemical transformations, such as H_2_O_2_ oxidation of dopamine to dopachrome, NADH to NAD^+^, or the generation of chemiluminescence in the presence of H_2_O_2_/luminol^49–50^. Moreover, conjugation of the hemin/G-quadruplex to anti-substrate aptamer constituents yielded nucleoapzymes emulating the active sites of native enzymes^51^. Accordingly, D-pA_20_ and L-pA_20_ extended with G-rich sequence tethers were annealed with D-pA_20_ and L-pA_20_, respectively, at a ratio of 1:9 to assemble G-rich sequence tether-modified M- and P-helical fibers, that after interacting with hemin yielded the respective hemin/G-quadruplex-modified M- and P-helical CA/pA_20_ fibers, Figure 4A. The SEM images of the respective helical fibers are displayed in Figure 4B. Formation of the respective helical fibers is further supported by the CD spectra (Figure 4C) and the g_CD_ (Figure S15). The integration of G-quadruplexes on the M- and P-helical fibers were confirmed by interacting the respective fibers with thioflavin T and monitoring the fluorescence of the resulting thioflavin T/G-quadruplex complexes, Figure S16. While thioflavin T lacks fluorescence in the absence of G-quadruplex, the resulting purified G-quadruplex-modified M- and P-helical fibers show similar fluorescence intensity (λ_ex_ =440 nm, λ_em_ =490 nm) of the thioflavin T/G-quadruplex units, indicating similar loading of the G-quadruplexes on the M- and P-helical fibers. Using appropriate calibration curves relating the fluorescence intensities of the thioflavin T/G-quadruplex unit to its concentrations, Figure S16, the concentrations of the G-quadruplexes linked to the M- and P-helical structures were calculated to be 0.976 µM and 0.970 µM, respectively. The chirality transfer functions of the hemin/G-quadruplex-modified M- and P-helical fibers are reflected by the catalyzed enantioselective oxidation of L- and D-DOPA to dopachrome with H_2_O_2_, Figure 4D and 4E. The catalytic oxidation of D-DOPA by the hemin/G-quadruplex-functionalized M-helical fibers is ca. 1.9-fold higher as compared to that of L-DOPA (*V*_max_ = 7.06 µM min^-1^, *K*_M_ = 7.33 µM for the oxidation of D-DOPA, and *V*_max_ = 4.46 µM min^-1^, *K*_M_ = 7.62 µM for the oxidation of L-DOPA, Table S3). In contract, the catalytic oxidation of L-DOPA by the hemin/G-quadruplex-functionalized P-helical fibers is ca. 2.2-fold higher as compared to that of D-DOPA (*V*_max_ = 8.23 µM min^-1^, *K*_M_ = 8.39 µM for the oxidation of L-DOPA, and *V*_max_ = 5.30 µM min^-1^, *K*_M_ = 9.92 µM for the oxidation of D-DOPA, Table S4). It should be noted that the hemin/G-quadruplex-tethered D- and L-pA_20_ strands reveal similar, non-enantioselective oxidation rates toward L- and D-DOPA, Figure S17. Also, the bare M- and P-helical fibers do not show, in the presence of hemin, any catalytic activity toward the oxidation of L- and D-DOPA, Figure S18. Moreover, the bare M- and P-helical fibers reveal similar catalytic oxidation rates for L- and D-DOPA in the presence of diffusional hemin/G-quadruplexes, Figure S18. The interactions of hemin/G-quadruplex-modified M- and P-helical fibers with L- and D-DOPA were further explored by isothermal titration calorimetry (ITC) experiments, Figure S19. The hemin/G-quadruplex-modified M-helical fibers exhibit a *K*_D_ value of 195 ± 41 nM toward D-DOPA, whereas a higher *K*_D_ value of 267 ± 69 nM toward L-DOPA is observed for M-helical fibers, indicating a higher binding affinity toward D-DOPA. In contrast, the hemin/G-quadruplex-modified P-helical fibers show a higher affinity toward L-DOPA (*K*_D_ = 193 ± 112 nM), as compared with a lower binding affinity for D-DOPA (*K*_D_ = 274 ± 60 nM). These results are consistent with the enantioselective catalytic performance demonstrated by the hemin/G-quadruplex-modified M- and P-helical fibers. The higher binding affinity of D-DOPA to the hemin/G-quadruplex-modified M-fibers leads to enhanced catalytic oxidation of D-DOPA relative to L-DOPA, whereas the higher binding affinity of L-DOPA to the hemin/G-quadruplex-functionalized P-helical fibers results in enhanced catalytic oxidation of L-DOPA as compared to D-DOPA.

Furthermore, the chirality of the hemin/G-quadruplex-modified helical fibers and the resulting enantioselectivity toward H_2_O_2_ oxidation of L- and D-DOPA by the helical fibers can be modulated by the composition of the fibers. Mixture of D-pA_20_ and L-pA_20_ with variable ratios and G-rich sequence-tethered pA_20_ (10%) were annealed in the presence of CA and Mg^2+^ to yield the sequestered hemin/G-quadruplex-functionalized composite fibers. The chiroptical properties and accompanying SEM images of the composite fibers are presented in Figure 4F and S20, demonstrating gradual modulation of the fiber chiralities. Increasing the percentage of L-pA_20_ in the mixture leads to a progressive increase in the screw angle of the M-helical fibers and at a 1:1 ratio of D-pA_20_ to L-pA_20_, no helicity is observed in the fiber, Figure S20A and S20B. Similarly, the positive CD band of M-helical fibers decreases as increasing in the percentage of L-pA_20_ in the mixture and at equimolar racemic mixture of D-pA_20_ and L-pA_20_, the CD band of the fibers is totally depleted, Figure 4F and Figure S20C. Further increase in the L-pA_20_ content as compared to the D-pA_20_ decreases the screw angel of the helical fibers in the mirror-image direction, consistent with the progressively enhanced negative CD band of the P-helical assemblies. These tunable chiral properties of the helical fibers are further reflected in their modulated enantioselectivity toward the catalytic H_2_O_2_ oxidation of L- and D-DOPA by the fibers. As the content of D-pA_20_, as compared to L-pA_20_ in the fibers, increases, the catalytic H_2_O_2_ oxidation of D-DOPA is enhanced, Figure S21. In turn, increasing the content of L-pA_20_, as compared to D-pA_20_ in the fibers, enhances the catalytic oxidation of L-DOPA, Figure S21. The overall modulation of the enantioselective oxidation of L- or D-DOPA by the composite helical fibers is presented in Figure 4G.

**Figure 4.**
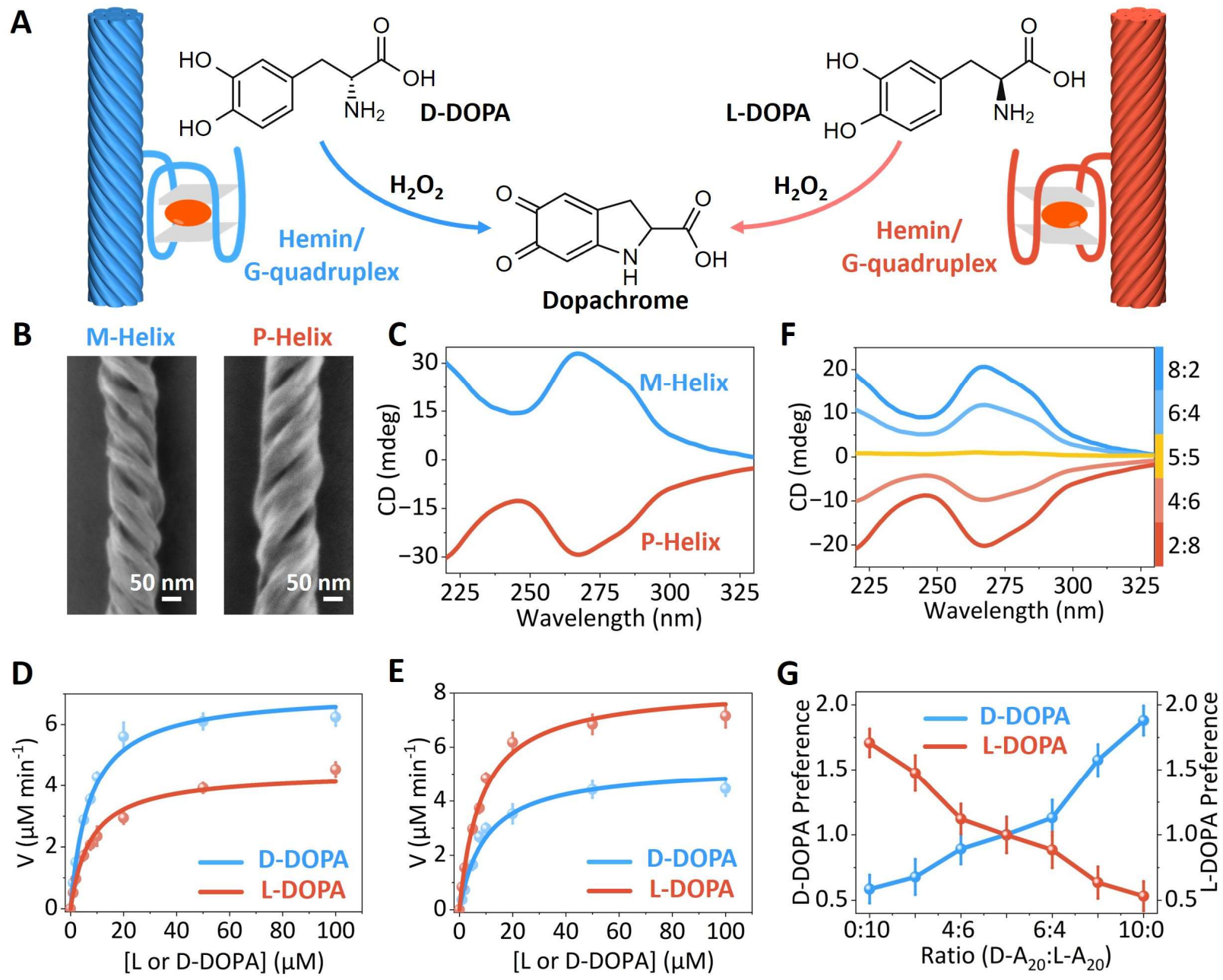
(A) Schematic hemin/G-quadruplex-modified M-helical CA/D-pA_20_ and P-helical CA/D-pA_20_ fibers for the enantioselective oxidation of L- and D-DOPA to dopachrome by H_2_O_2_. (B) SEM images of the hemin/G-quadruplex-tethered M- and P-helical fibers. (C) CD spectra of the hemin/G-quadruplex-tethered M- and P-helical fibers. (D) Enantioselective oxidation of L- and D-DOPA by H_2_O_2_ using hemin/G-quadruplex-modified M-helical CA/D-pA_20_ fibers. (E) Enantioselective oxidation of L- and D-DOPA by H_2_O_2_ using hemin/G-quadruplex-modified P-helical CA/L-pA_20_ fibers. (F) CD spectra corresponding to hemin/G-quadruplex-functionalized fibers consisting of variable ratios of D-pA_20_ to L-pA_20_. (G) Orthogonal enantioselective oxidation of L-/D-DOPA by H_2_O_2_ using the hemin/G-quadruplex-modified fibers composed of variable ratios of D-pA_20_ to L-pA_20_ constituents in the fibers.

A further helical fiber-guided enantioselective oxidation of D- and L-DOPA is depicted in Figure 5A. Bpy-tethered D- and L-pA_20_ strands were annealed in the presence of CA and Mg^2+^ to self-assemble into bpy-modified M- and P-helical fibers, respectively. The resulting M- and P-helical fibers were interacted with Cu^2+^ at a 1:5 molar ratio to yield Cu^2+^/bpy-functionalized M- and P-helical CA/pA_20_ fibers. (The purity of the bipyridine-modified pA_20_ was confirmed by high-performance liquid chromatography (HPLC) and mass spectra analysis, Figure S22 and S23. Moreover, Cu^2+^ mixed with bpy ligand at molar ratios of 1:1, 1:2 and 1:3 revealed that only at the ratio of 1:1, the Cu^2+^/bpy complex exhibited catalytic activities toward H_2_O_2_ oxidation of L- and D-DOPA to dopachrome, Figure S24.) The preparation method of Cu^2+^/bpy-functionalized fibers ensures a 1:1 Cu^2+^/bpy stoichiometry in the Cu^2+^/bpy-functionalized fibers. The SEM images corresponding to the Cu^2+^/bpy-functionalized M- and P-helical fibers are presented in Figure 5B. The CD spectra and g_CD_ spectra corresponding to the Cu^2+^/bpy-functionalized M- and P-helical fibers are presented in Figure 5C and Figure S25. ITC measurements revealed almost identical *K*_D_ values for the binding of Cu^2+^ to the bpy-functionalized M- and P-helical fibers, Figure S26. Knowing the total concentration of the bpy-modified pA_20_, we estimate that in the presence of auxiliary Cu^2+^ (50 µM), the concentrations of Cu^2+^/bpy complexes associated with the M- and P-helical fibers are 7.76 µM and 7.15 µM, respectively. The Cu^2+^/bpy-functionalized M- and P-helical fibers were, then examined as catalysts for the enantioselective H_2_O_2_ oxidation of L- and D-DOPA, Figure 5D and 5E. The rates of L-DOPA oxidation by H_2_O_2_ in the presence of Cu^2+^/bpy-functionalized M-helical fibers are ca. 1.85-fold higher as compared to that of D-DOPA (*V*_max_ = 3.57 µM min^-1^, *K*_M_ = 9.36 µM for the oxidation of L-DOPA, and *V*_max_ = 2.37 µM min^-1^, *K*_M_ = 11.51 µM for the oxidation of D-DOPA, Table S5). In contrast, the Cu^2+^/bpy-functionalized P-helical fiber-catalyzed oxidation of D-DOPA by H_2_O_2_ to form dopachrome is ca. 2.24-fold enhanced as compared to that of L-DOPA (*V*_max_ = 3.88 µM min^-1^, *K*_M_ = 9.72 µM for the oxidation of D-DOPA, and *V*_max_ = 2.44 µM min^-1^, *K*_M_ = 13.59 µM for the oxidation of L-DOPA, Table S6). Control experiments revealed that the bpy ligand and Cu^2+^ has no catalytic effect on L- and D-DOPA oxidation and the diffusional Cu^2+^/bpy complex has a comparable catalytic activity toward L- and D-DOPA oxidation by H_2_O_2_, Figure S27. Also, Cu^2+^/bpy-modified D-pA_20_ and L-pA_20_ show comparable, almost indistinguishable, catalytic H_2_O_2_ oxidation of L- and D-DOPA, Figure S28. Moreover, the bare (bpy ligand-free) M- and P-helical fibers, in the presence of diffusional Cu^2+^/bpy complex, lead to comparable catalytic oxidation rates of L- and D-DOPA by H_2_O_2_, Figure S29. That is, enantioselective oxidation of L- and D-DOPA by H_2_O_2_, in the presence of Cu^2+^/bpy complexes, requires the intimate spatial functionalization of the M- and P-helical fibers with the catalytic Cu^2+^/bpy complexes. Thus, chirality transfer resulting in enantioselective oxidation of L- and D-DOPA presumably requires spatial proximity between the catalytic sites and the chiral environments in the hybrid catalytic assemblies. Moreover, ITC measurements probing the interactions of L- and D-DOPA with Cu^2+^/bpy-functionalized M- and P-helical fibers reveal *K*_D_ values of L- and D-DOPA to the M-helical fibers corresponding to 639 ± 85 nM and K_d_ = 886 ± 118 nM, respectively, whereas the *K*_D_ of D- and L-DOPA to the P-helical fibers corresponding to 1110 ± 159 nM and 686 ± 90 nM, respectively, Figure S30. Accordingly, the binding affinities of D- and L-DOPA with the Cu^2+^/bpy-functionalized M- and P-helical fibers coincide with the enantioselectivities demonstrated by the catalytic fibers.

**Figure 5.**
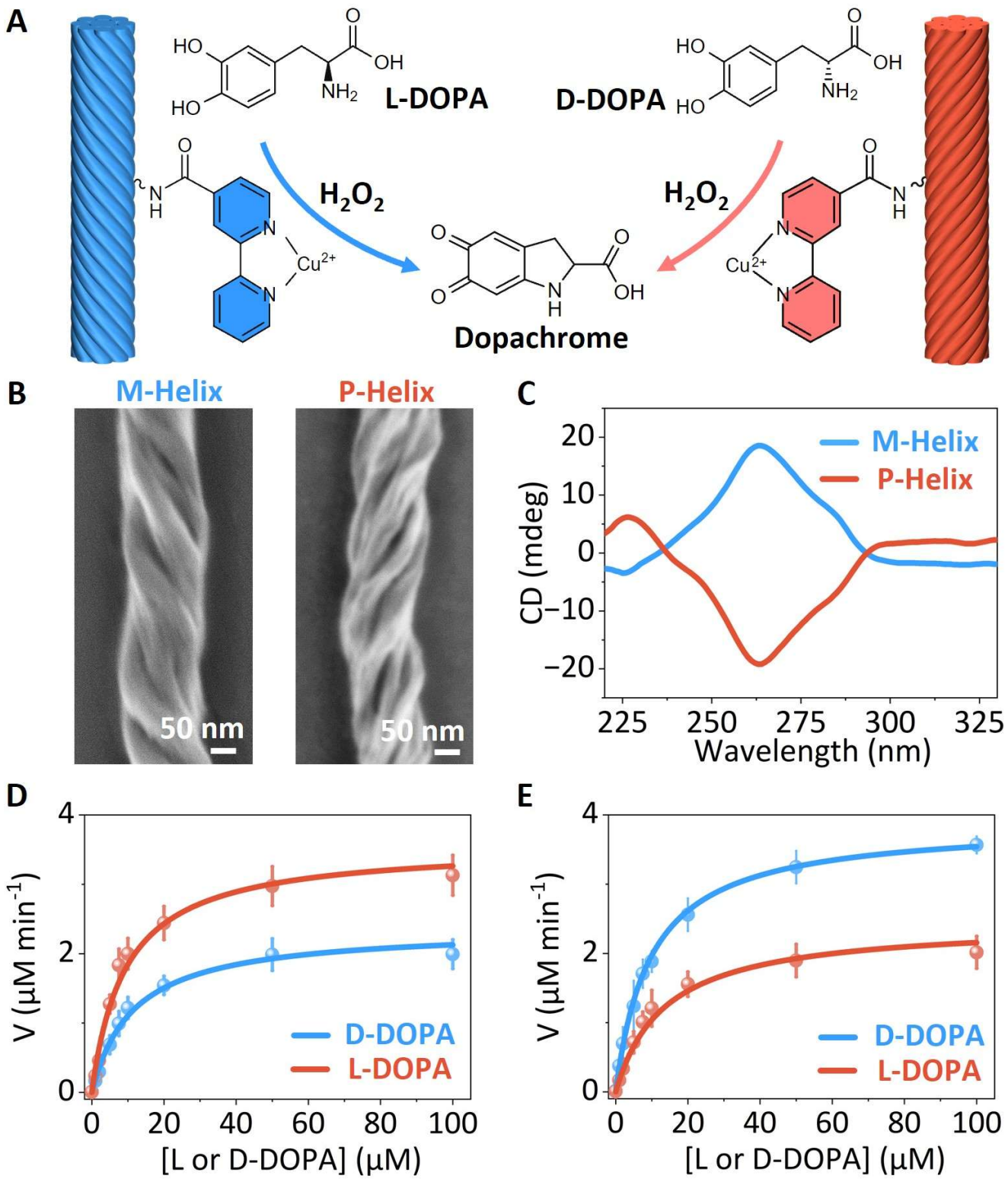
(A) Schematic Cu^2+^/bpy-modified M-helical CA/D-pA_20_ and P-helical CA/L-pA_20_ fibers for the enantioselective oxidation of L- and D-DOPA to dopachrome by H_2_O_2_. (B) SEM images of the Cu^2+^/bpy-functionalized M- and P-helical fibers. (C) CD spectra of the Cu^2+^/bpy-tethered M- and P-helical fibers. (D) Enantioselective oxidation

### Topological intertwining of M- and P-helical fibers

The successful assembly of D- or L-pA_20_ into M- or P-helical fibers in the presence of CA and Mg^2+^ raised the possibility of modifying the D- or L-pA_20_ chains with extended barcode tethers that include a palindromic (AT)_2_ sequence to probe possible topological functions, Figure 6A. Interestingly, annealing of the palindromic barcode-tethered D- or L-pA_20_ in the presence of CA and Mg^2+^ led to barcode-crosslinked supercoiled helical structures, demonstrating inverted helicities. The palindromic (AT)_2_ barcode tethers associated with D-pA_20_-assemblied M-helical fibers lead to barcode-driven inter-bridged supercoiled structures revealing outer P-helicity (P(M)-helices), whereas the barcodes associated with the L-pA_20_-assemblied P-helical fibers lead to barcode-driven inter-bridged supercoiled frameworks exhibiting M-helicity (M(P)-helices). These barcode-driven helicity inversion phenomena of M- or P-helical fibers upon formation of the supercoiled helical structures are evident from the confocal fluorescence microscopy images, Figure 6B and 6C. The hybrid supercoiled P(M) and M(P) composite helical structures are further supported by lower CD intensities, as compared to the non-bridged M- or P-helical fibers, Figure 6D and S31. (For further barcode-triggered formation and dissociation of intertwined supercoiled fibers demonstrating helicity inversion, see Figure S32 and accompanying discussion.)

**Figure 6.**
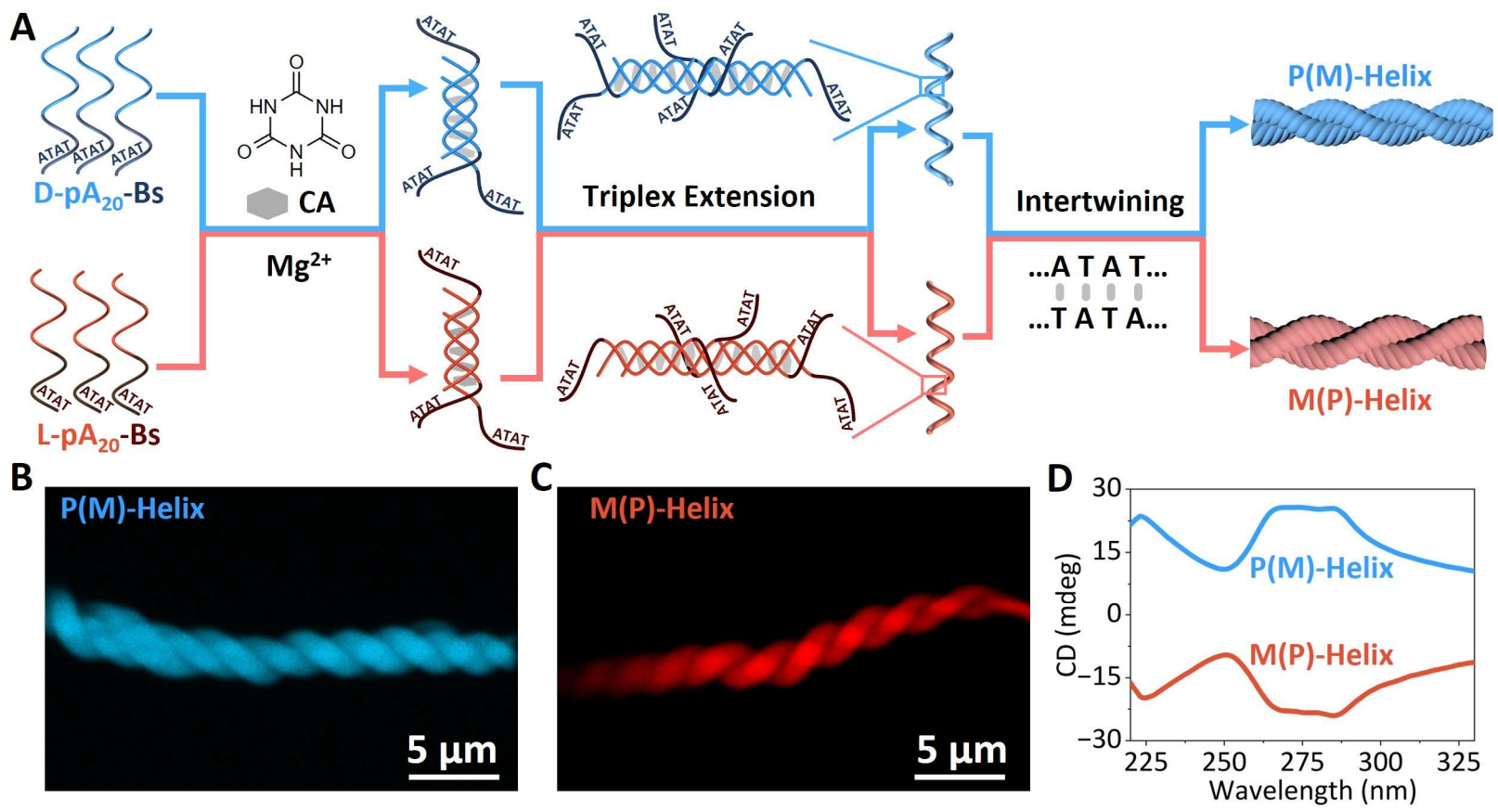
(A) Schematic assembly of supercoiled P(M)- and M(P)-helical structures, revealing hierarchical helicity inversion mediated by palindromic (AT)_2_ barcode tethers that dictate inter-bridging of the fiber constituents. (B) Confocal fluorescence microscopy image of Cy3-labeled supercoiled P(M)-helical fiber formed upon barcode-bridging M-helical fibers. (C) Confocal fluorescence microscopy image of Cy5-labeled supercoiled M(P)-helical fiber formed upon barcode-bridging P-helical fibers. (D) CD spectra of supercoiled P(M)- and M(P)-helical fibers. of L-DOPA and D-DOPA by H_2_O_2_ using Cu^2+^/bpy-modified M-helical CA/D-pA_20_ fibers. (E) Enantioselective oxidation of L-DOPA and D-DOPA by H_2_O_2_ using Cu^2+^/bpy-modified P-helical CA/L-pA_20_ fibers.

### Conclusions and perspective

The study has introduced mirror-image M- and P-helical structures of synthetic DNA fibers, the chirality transfer functions of the helical assemblies, reflected by chiroptical properties of a fiber-associated achiral chromophore, and the enantioselective catalysis stimulated by the fibers. The chirality transfer-induced catalytic transformations introduced innovative functional catalytic frameworks. Identification of potential applications of the chirality transfer capacities of the helical fibers is, however, a major future challenge. The diastereomeric interactions of the helical framework with chiral substrates suggest a versatile pathway for the use of the helical fibers for enantioselective separation and enantioselective catalytic transformations. Furthermore, the successful assembly of DNAzyme- or ligand-tethered M- and P-helical structures suggests that multi catalysts could be assembled on the helical fibers, resulting in operation of chirality transfer-induced catalytic cascades in the confined fiber frameworks, leading to effective bioreactor-driven transformations. Moreover, an important outcome of the project rests on the chiroptical transfer features of the helical fibers on achiral constituents, reflected by CPL. In fact, CPL-generating materials attract substantial recent research efforts and diverse applications of these materials were suggested, including the development of 3D optical displays^52^, information encryption and anti-counterfeiting^53^, and chiroptical sensing^54^. Nevertheless, the |g_lum_| and luminescence quantum yields of most of the CPL materials are low, prohibiting their practical application. The M- and P-helical fibers, developed in our study, demonstrate, however, a relatively high |g_lum_| value, ca. 2×10^-2^. This result, together with the successful assembly of bipyridine-modified helical fibers, suggest the possible coupling of highly luminescent metal complexes to the bipyridine ligand (e.g., Ru^2+^-bipyridine or lanthanide complexes) that could significantly enhance the CPL properties of these materials.

Moreover, the results presented in our study might have significant implications on chemical evolution of functional chiral DNA structures under prebiotic conditions. The study demonstrated the scaling of the fundamental D-ribose (or L-ribose) units embedded in polyadenine into helical cyanuric acid-stabilized triplex filaments, that underwent hierarchical transitions into helicity-inverted mirror-image supramolecular fibers and subsequently reconfiguration into helicity-inverted supercoiled fibers. Emerging chirality transfer properties of the helicity-inverted structures were demonstrated, suggesting potential evolutionary pathways within a DNA world under prebiotic conditions^55–57^.

## Acknowledgments

This work was supported by the National Natural Science Foundation of China (22377112, 22090050, U24A20502), the National Key R&D Program of China (2021YFA1200400), and the Natural Science Foundation of Shenzhen (JCYJ20220530162406014).

