## Supplementary material for "Mirror-Image Synthetic DNA Helical Fibers for Chiroptical and Enantioselective Catalytic Applications": Supporting Information.pdf

### Materials and Methods

#### Materials

All oligonucleotide sequences were synthesized and supplied by Hippo Biotechnology Co., Ltd. with high-performance liquid chromatography (HPLC) purification. The detailed sequences are summarized in **Table S1**. The molar concentrations of all nucleic acid samples were quantified via UV-vis spectroscopy by measuring the absorbance at 260 nm. Cyanuric acid (CA) was purchased from Sa'en Chemical Technology Co., Ltd. Magnesium chloride ($MgCl_2$), copper chloride ($CuCl_2$), and 2,2′-bipyridine-4-carboxylic acid (bpy) were obtained from Sinopharm Chemical Reagent Co., Ltd. 1-Ethyl-3-(3-dimethyl-aminopropyl) carbodiimide hydrochloride (EDC) and N-hydroxy-succinimide (NHS) were supplied by Macklin. Thioflavin T (ThT), L-DOPA and D-DOPA were acquired from Aladdin Biochemical Technology Co., Ltd. Hoechst 33258 was procured from Solarbio Science & Technology Co., Ltd. All chemical reagents used throughout the experiments were of analytical grade and utilized without additional purification. Ultrapure deionized water with a resistivity of 18.2 MΩ·cm was adopted for the preparation of all aqueous solutions.

#### Preparation of M- and P-helical CA/$pA_{20}$ fibers

M-helical CA/D-$pA_{20}$ and P-helical CA/L-$pA_{20}$ fibers were assembled by annealing CA with 20-nt D- and L-polyadenine ($pA_{20}$) strands, respectively, in the presence of $MgCl_2$. $pA_{20}$ strands were dissolved in 1×TE buffer (10 mM Tris-HCl, 1 mM EDTA, pH 8.0) to get a 100 μM stock solution. CA (20 mM) in 1×TE buffer (final pH 6.5) was obtained by sonication-assisted dissolution. Subsequently, $pA_{20}$, CA and $MgCl_2$ were mixed sequentially in a total volume of 0.1 mL at final concentrations of 10 μM (200 μM adenine bases), 15 mM and 50 mM, respectively (final pH of the mixture is 7.0). The mixture was vortexed in tightly sealed 0.2 mL microcentrifuge tube, followed by heating at 95 °C for 5 min and then slowly cooling to room temperature over 4 h in a dry metal bath (D1100 Accublock Digital, Labnet International). The resulting helical fibers were collected by centrifugation (3000 rpm, 10 min) and stored in fresh 1×TE buffer supplemented with 15 mM CA and 50 mM $MgCl_2$ (final pH of the mixture is 7.0). The yield of helical fibers was determined by quantifying the residual $pA_{20}$ in the supernatant. To investigate the pH-dependent self-assembly of M-helical CA/D-$pA_{20}$ fibers, samples were prepared in 0.1 M acetate buffers (pH 2.5–8.0) following the protocol described above. The effect of $Mg^{2+}$ concentration was examined by annealing CA and D-$pA_{20}$ at pH 7.0 with $Mg^{2+}$ concentrations of 0, 1, 10, 12.5, 15, 20, 50 and 100 mM. The effect of pA strand length on the assembly of CA/D-pA fibers was examined using the same protocol with D-$pA_5$, D-$pA_{10}$, D-$pA_{15}$, D-$pA_{20}$, D-$pA_{25}$, D-$pA_{30}$, D-$pA_{40}$ and D-$pA_{50}$. The helical CA/$pA_{20}$ fibers with tunable chiral degree were fabricated by annealing CA with the mixture of D-$pA_{20}$ and L-$pA_{20}$ at varying molar ratios (1:9, 2:8, 3:7, 4:6, 5:5, 6:4, 7:3, 8:2 and 9:1) following the same procedure employed for the preparation of M- and P-helical CA/$pA_{20}$ fibers.

#### Preparation of Hoechst 33258-modified M- and P-helical CA/$pA_{20}$ fibers

A 10 mM stock solution of Hoechst 33258 was prepared with ultrapure water. The helical (M- or P-) fibers were mixed with Hoechst 33258 at a molar ratio of adenine bases to Hoechst 33258 of 1:1 and stirred for 1 h at room temperature in the dark to prevent light- and heat-induced degradation of the dye. The mixture was then centrifuged at 3000 rpm for 5 min to remove the free unassociated Hoechst 33258. The pelleted Hoechst 33258-modified M- and P-helical fibers were redispersed in 1×TE buffer supplemented with 15 mM CA and 50 mM $MgCl_2$.

#### Preparation of hemin/G-quadruplex-functionalized M- and P-helical CA/$pA_{20}$ fibers

Hemin/G-quadruplex-functionalized helical fibers were fabricated through annealing the mixture of G-rich sequence-extended $pA_{20}$ ($pA_{20}$-G) and $pA_{20}$ strands in the presence of CA and $Mg^{2+}$. The functionalized M- and P-helical fibers were assembled from D-DNA and L-DNA, respectively. Initially, $pA_{20}$-G and $pA_{20}$ were mixed at a molar ratio of 1:9, and then CA, $MgCl_2$ and KCl were subsequently added to give final concentrations of 10 μM (total DNA), 15 mM, 50 mM and 100 mM, respectively. The mixture was subjected to the above-mentioned annealing and purification procedures, yielding the G-quadruplex-functionalized helical fibers. Afterwards, hemin chloride was introduced at a hemin-to-DNA stands in fibers molar ratio of 10:1, and the resultant mixture was shaken continuously for 1 h at room temperature in dark to facilitate full binding of hemin to the G-quadruplex-functionalized helical fibers. The mixture was subsequently centrifuged at 3000 rpm for 5 min to eliminate free hemin, and the resulting hemin/G-quadruplex-functionalized fiber were stored in fresh 1×TE buffer supplemented with 15 mM CA, 50 mM $MgCl_2$ and 100 mM KCl (final pH of the mixture is 7.0). Hemin/G-quadruplex-modified helical CA/$pA_{20}$ fibers with tunable chiral degrees were fabricated by annealing CA with D-$pA_{20}$-G and the mixture of D-$pA_{20}$ and L-$pA_{20}$ at varying D-DNA to L-DNA molar ratios (1:9, 2:8, 3:7, 4:6, 5:5, 6:4, 7:3, 8:2 and 9:1) following the same procedure employed for the preparation of hemin/G-quadruplex-modified M- and P-helical CA/$pA_{20}$ fibers.

#### Synthesis of bipyridine-modified D-$pA_{20}$ and L-$pA_{20}$ conjugates

The carboxyl group of 4-carboxy-2,2′-bipyridine was activated via EDC/NHS to form active esters, which reacted with primary amines of 3′-amino-modified $pA_{20}$ (D- or L-) to yield bipyridine-conjugated $pA_{20}$ ($pA_{20}$-bpy). First, 4-carboxy-2,2′-bipyridine (10 mM in MES buffer, pH 5.5) was mixed with EDC and NHS at a -COOH:EDC:NHS molar ratio of 1:2:5. The fresh mixture was incubated in dark at 20–25 °C for 30 min with occasional mixing. Then, amino-modified $pA_{20}$ and PB buffer (pH 7.5) were added to the activated solution to adjust pH to 7.2–7.4 (total volume: 200 μL). After overnight incubation at 4 °C, the reaction was quenched using Tris-HCl (pH 8.0) and kept at room temperature for 15 min. The crude mixture was purified with a 3 kDa MWCO ultrafiltration unit via repeated washing with nuclease-free water. The purified bipyridine-modified $pA_{20}$ strands were collected by reverse centrifugation. Finally, HPLC-MS characterization was performed.

#### Preparation of $Cu^{2+}$/bpy-functionalized M- and P-helical CA/$pA_{20}$ fibers

Bpy-functionalized M-helical CA/D-$pA_{20}$ fibers and P-helical CA/L-$pA_{20}$ fibers were assembled by annealing CA with D-$pA_{20}$-bpy and L-$pA_{20}$-bpy, respectively, in the presence of $Mg^{2+}$. $pA_{20}$-bpy, CA and $MgCl_2$ were mixed at the final concentration of 10 μM, 15 mM and 50 mM, respectively (note that, 10 mM MES buffer at pH 6.5 was used instead of TE buffer to avoid interference from Tris-$Cu^{2+}$ coordination). The mixture was then subjected to the above-mentioned annealing and purification procedures to get bpy-functionalized M- and P-helical fibers. The bpy-functionalized helical fibers were then mixed with $CuCl_2$ at a molar ratio of $pA_{20}$-bpy in the helical fibers to $CuCl_2$ of 1:5, and the mixture was shaken continuously for 1 h at room temperature in dark to allow the coordination of $Cu^{2+}$ ions with the bpy-functionalized helical fibers. The resultant mixture was centrifuged at 3000 rpm for 5 min to eliminate free $Cu^{2+}$. The collected $Cu^{2+}$/bpy-functionalized M- and P-helical fibers were redispersed in 10 mM MES buffer (pH 6.5) supplemented with 15 mM CA and 50 mM $MgCl_2$.

#### Preparation of P(M)- and M(P)-helical CA/$pA_{20}$ fibers

P(M)-helical CA/D-$pA_{20}$ and M(P)-helical CA/L-$pA_{20}$ fibers were assembled using the same protocol as that used for M- and P-helical fibers with barcode-tethered D-$pA_{20}$ (D-$pA_{20}$-Bs) and L-$pA_{20}$ (L-$pA_{20}$-Bs), respectively, in the presence of 100 mM $MgCl_2$.

#### Photo-triggered dissociation of P(M)-helical CA/D-$pA_{20}$ fibers

Photoresponsive P(M)-helical CA/D-$pA_{20}$ fibers were synthesized following the same protocol as that for P(M)-helical CA/D-$pA_{20}$ fibers, using D-$pA_{20}$-PC-Bs strands including *o*-nitrophenyl phosphate ester caging units between $pA_{20}$ and barcode sequence. The resulting fibers were incubated with Cy5-labelled D-$pT_{20}$ (2 μM, hybridized with the $pA_{20}$ segments) and Cy3-labelled D-Bs′ (2 μM, hybridized with the barcode segment) at room temperature in dark for 10 min to yield labelled photoresponsive helicity-inverted P(M)-helical CA/D-$pA_{20}$ fibers. The P(M)-helical fiber solution was irradiated for 3 min using 365 nm UV light at an irradiance of 30 mW $cm^{-2}$, with the light source placed 2 cm away from the sample, to cleavage of the *o*-nitrophenyl phosphate ester caging units. The samples before and after irradiation were imaged under identical confocal acquisition parameter.

#### Catalytic $H_2O_2$ oxidation of L- and D-DOPA by hemin/G-quadruplex-functionalized M- and P-helical fibers

The catalytic activities at varied concentrations of DOPA (L- or D-) were evaluated by sequentially mixing hemin/G-quadruplex-functionalized helical (M- or P-) fibers, DOPA (L- or D-) and $H_2O_2$ in 1 × TE buffer to a total volume of 0.1 mL, at final concentrations of 10 μM (total DNA), the indicated concentrations (0, 1, 2, 5, 7.5, 10, 20, 50 and 100 μM) and 2 mM, respectively. The time-dependent absorbance changes of the mixture were monitored at 475 nm using a 1 cm-path-length quartz cuvette at room temperature. The initial reaction velocity was calculated as follow:

$$\nu = \frac{\Delta A / \Delta t}{\varepsilon \times l}$$

Where $v$ is initial reaction velocity, $\Delta A/\Delta t$ is the initial slope of the absorbance-time curve, $\varepsilon$ is the molar absorption coefficient of dopachrome ($\varepsilon_{475\ nm} = 3600\ M^{-1}\ cm^{-1}$), and $l$ is the optical path length of the cuvette ($l$ = 1 cm).

The Michaelis-Menten constant was calculated as follow:

$$\nu = \frac{V_{max} \times [S]}{K_M + [S]}$$

Where $v$ is the initial reaction velocity, $V_{\text{max}}$ is the maximum reaction velocity when all catalytic active sites are saturated with the substrate, $[S]$ is the concentration of the substrate and $K_M$ is the Michaelis constant.

Control experiments were performed using the same procedure under the following conditions:

(I) Catalytic $H_2O_2$ oxidation of DOPA (L- or D-) by hemin/G-quadruplex-tethered

$pA_{20}$ (D- or L-) strands: 1 μM G-quadruplex-tethered $pA_{20}$ (D- or L-) strands, 20 μM hemin, 50 μM DOPA (L- or D-) and 2 mM $H_2O_2$.

(II) Catalytic $H_2O_2$ oxidation of DOPA (L- or D-) by bare helical (M- or P-) fibers in the presence of free hemin: 10 μM (total DNA) helical (M- or P-) fibers, 20 μM hemin, 50 μM DOPA (L- or D-) and 2 mM $H_2O_2$.

(III) Catalytic $H_2O_2$ oxidation of DOPA (L- or D-) by bare M- and P-helical fibers in the presence of free hemin/G-quadruplex complexes: 9 μM (total DNA) helical (M- or P-) fibers, 1 μM $pA_{20}$-G, 20 μM hemin, 50 μM DOPA (L- or D-) and 2 mM $H_2O_2$.

#### Catalytic $H_2O_2$ oxidation of L- and D-DOPA by $Cu^{2+}$/bpy-functionalized M- and P-helical fibers

The catalytic activity at varied concentrations of DOPA (L- or D-) was evaluated by sequentially mixing $Cu^{2+}$/bpy-functionalized helical (M- or P-) fibers, DOPA (L- or D-) and $H_2O_2$ in 10 mM MES buffer (pH 6.5) to a total volume of 0.1 mL, at final concentrations of 10 μM (total DNA), the indicated concentrations (0, 1, 2, 5, 7.5, 10, 20, 50 and 100 μM) and 20 mM, respectively. The time-dependent absorbance changes of the mixture were monitored at 475 nm using a 1 cm-path-length quartz cuvette at room temperature. The initial reaction velocity and the Michaelis-Menten constant were calculated as described above.

Control experiments were carried out using the same procedure under the following conditions:

(I) Catalytic oxidation of 50 μM DOPA (L- or D-) with 20 mM $H_2O_2$ by $Cu^{2+}$/bpy complexes at $Cu^{2+}$:bpy molar ratios of 1:1, 1:2 and 1:3. 50 μM $Cu^{2+}$ was pre-incubated with 50 μM, 100 μM, or 150 μM bpy for 12 h to get the respective $Cu^{2+}$/bpy complexes.

(II) Catalytic oxidation of 50 μM DOPA (L- or D-) with 20 mM $H_2O_2$ by: (i) 10 μM free bpy; (ii) 100 μM free $Cu^{2+}$; (iii) diffusional 10 μM $Cu^{2+}$/bpy (1:1) complexes; and (iv) 10 μM $Cu^{2+}$/bpy-modified $pA_{20}$ (D- or L-) oligonucleotides; and (iv) bare helical (M- or P-) fibers (without tethered bpy) in the presence of diffusional 10 μM $Cu^{2+}$/bpy complexes.

#### Characterization

UV-vis absorption spectra were collected on a Shimadzu UV-2600 spectrophotometer. Scanning electron microscopy (SEM) images were acquired using a ZEISS Crossbeam 350 dual-beam SEM operated at an accelerating voltage of 1 kV. Prior to SEM imaging, a thin platinum layer was sputter-deposited onto the surface of helical fibers to enhance surface electrical conductivity. Confocal imaging was carried out using a ZEISS LSM980 (Carl Zeiss, Germany) equipped with a 63× oil-immersion objective and the Airyscan super-resolution imaging mode. Prior to each image acquisition, 10 μL of sample was loaded onto a confocal-grade glass cuvette and allowed to settle for at least 10 min. Dual-channel acquisition was performed for Cy3 and Cy5. Blue channel: Cy3 ($\lambda_{ex}$ = 548 nm, $\lambda_{em}$ = 380–608 nm); red channel: Cy5 ($\lambda_{ex}$ = 650 nm, $\lambda_{em}$ = 380–735 nm). HPLC separation was carried out using 20 mM triethylamine-acetic acid buffer and acetonitrile as mobile phases under gradient elution (flow rate: 1.0 $mLmin^{-1}$, column temperature: 35 °C). MS analysis was performed with an ESI source (water/acetonitrile = 1:1, v/v) covering an *m*/*z* range of 1500–6000.

Circularly dichroism (CD) spectra of M- and P-helical fibers were recorded on a JASCO J-1500 spectropolarimeter, equipped with an internal circulating cooling water unit and a Peltier temperature controller to precisely regulate the annealing rate. The sample solution was homogenized with a pipette and transferred into a quartz cuvette with a 0.1 mm optical path length. Then CD spectra were recorded at 25 °C (scanning speed: 100 nm/min, bandwidth: 1 nm, 2 accumulations). For experiments with different cooling rates during annealing, sample solutions containing 10 μM D-$pA_{20}$, 15 mM CA and 50 mM $MgCl_2$ were loaded into a 1 mm-path quartz cuvette equipped with a temperature probe for real-time temperature monitoring. The cuvette was placed on a Peltier temperature controller, heated at 95 °C for 10 min to remove dissolved gas, and subsequently subjected to multiple cooling gradients for CD measurements. All CD data were normalized to a 0.1 mm optical path length for comparative analysis. The CD dissymmetry factor ($g_{CD}$) was calculated according to the equation: $g_{CD}$ =CD [mdeg] / (32980 × absorbance).

Circularly polarized luminescence (CPL) measurements were conducted on a JASCO CPL-300 spectrometer. The luminescence dissymmetry factor ($g_{lum}$) was calculated using the equation: $g_{lum}$ = CPL [mdeg] × ln10 / (32980×DC (V)). The dissymmetry factor was quantified at the characteristic absorption and emission bands of chiral fiber assemblies. Here, the DC refers to the direct-current voltage output proportional to the overall luminescence intensity.

Isothermal titration calorimetry (ITC) measurements were carried out at 25 °C on a MicroCal PEAQ-ITC calorimeter. Briefly, ultrapure water was filled into the reference cell of the ITC instrument. 300 μL of hemin/G-quadruplex- or $Cu^{2+}$/bpy-functionalized M- or P-helical fibers solution (10 μM of $pA_{20}$ in the helical fibers) was loaded into the sample cell. The injection syringe was filled with 5 mM D- or L-DOPA solution (for the titration of bpy-modified M- and P-helical fibers, the sample cell was loaded with bpy-modified M- or P-helical fibers and the injection syringe was filled with 500 μM $CuCl_2$). Following automatic thermal equilibration and a 600 s pre-delay, the substrate titrant was dispensed into the sample cell in 20 successive injections with the time interval of 150 s. The stirring speed was fixed at 600 rpm throughout the titration process. The integrated heat data were fitted via the MicroCal analysis software based on standard binding models to extract the thermodynamic parameters.

#### Oligonucleotides

**Table S1**. DNA sequences used in this study.

| Name | Sequence 5′→3′ |
| --- | --- |
| D-$pA_5$ | AAAAA |
| D-$pA_{10}$ | AAAAAAAAAA |
| D-$pA_{15}$ | AAAAAAAAAAAAAAA |
| D-$pA_{20}$ | AAAAAAAAAAAAAAAAAAAA |
| L-$pA_{20}$ | AAAAAAAAAAAAAAAAAAAA |
| D-$pA_{25}$ | AAAAAAAAAAAAAAAAAAAAAAAAA |
| D-$pA_{30}$ | AAAAAAAAAAAAAAAAAAAAAAAAAAAAAA |
| D-$pA_{40}$ | AAAAAAAAAAAAAAAAAAAAAAAAAAAAAAAAAAAAAAAA |
| D-$pA_{50}$ | AAAAAAAAAAAAAAAAAAAAAAAAAAAAAAAAAAAAAAAA<br>AAAAAAAAAA |
| D-$pA_{20}$-G | AAAAAAAAAAAAAAAAAAAAGTGGGTAGGGCGGGTTGG |
| L-$pA_{20}$-G | AAAAAAAAAAAAAAAAAAAAGTGGGTAGGGCGGGTTGG |
| D-$pA_{20}$-$NH_2$ | AAAAAAAAAAAAAAAAAAAA-C7 Amino |
| L-$pA_{20}$-$NH_2$ | AAAAAAAAAAAAAAAAAAAA-C7 Amino |
| D-$pA_{20}$-Bs | AAAAAAAAAAAAAAAAAAAAGACTGACTGACTATA |
| L-$pA_{20}$-Bs | AAAAAAAAAAAAAAAAAAAAGACTGACTGACTATA |
| D-Bs′ | Cy3-TATAGTCAGTCAGTC |
| L-Bs′ | Cy5-TATAGTCAGTCAGTC |
| D-$pA_{20}$-PC-Bs | AAAAAAAAAAAAAAAAAAAA/PC-Linker/GACTGACT<br>GACTATA |
| D-$pT_{20}$ | Cy5-TTTTTTTTTTTTTTTTTTTT |

Note: Oligonucleotides labeled in blue refer to D-DNA containing D-deoxyribose residues, whereas those labeled in red are synthetic L-DNA containing L-deoxyribose residues. The PC-Linker denotes an *o*-nitrophenyl phosphate ester that acts as a photoresponsive caging unit.

#### Simulations

##### A. Construction of initial models for right-handed CA/D-$pA_{160}$ and left-handed CA/L-$pA_{160}$ triplexes.

The noncovalent self-assembly of three single-stranded pA with CA gives rise to a helical CA/pA triplex. All-atom molecular dynamics (MD) simulations were performed to investigate the $Mg^{2+}$-induced assembly of M-helical CA/D-pA and P-helical CA/L-pA fibers. As the crystal structures of preassembled right-handed CA/D-pA and left-handed CA/L-pA triplexes are not available experimentally, we therefore constructed their atomic structures. In the present work, preassembled right-handed CA/D-$pA_{160}$ and left-handed CA/L-$pA_{160}$ triplexes were adopted as the initial modeling systems. The structure of the right-handed CA/D-$pA_{160}$ triplex contains three single stranded D-$pA_{160}$, coordinated with CA molecules. The initial model of the right-handed CA/D-$pA_{160}$ triplex is constructed by using a development version of the proto-Nucleic Acid Builder program (https://github.com/GT-NucleicAcids/pnab)[1]. For the hexad models of the right-handed CA/D-$pA_{160}$ triplex, the interlayer spacing between adjacent hexamer units was set to 3.4 Å, with a helical twist angle of +30°[1].

Because the left-handed CA/L-$pA_{160}$ triplex could not be directly generated using the proto-Nucleic Acid Builder program, its initial structure was constructed manually. Similar to the right-handed counterpart, the left-handed CA/L-$pA_{160}$ triplex was constructed with 160 stacked hexads, with all atoms within each hexad arranged in a coplanar configuration. The interlayer spacing was maintained at 3.4 Å, while the helical twist angle was set to −30°. The backbone conformation of the L-pA strand was constructed based on the deoxyadenosine (dA) backbone geometry of the Z-DNA crystal structure reported by S. Karthik et al[2]. The dihedral angle N9–C8–C1′–O4′, which characterizes the sugar-pucker conformation, was subsequently refined to achieve periodic wrapping of the pA strands around the exterior of the stacked hexad units. The resulting N9–C8–C1′–O4′ dihedral angle in the left-handed CA/L-$pA_{160}$ triplex was very close to that of the corresponding right-handed CA/D-$pA_{160}$ triplex.

#### B. Construction of initial models for M-helical CA/D-pA and P-helical CA/L-pA fibers.

The constructed right-handed CA/D-$pA_{160}$ and left-handed CA/L-$pA_{160}$ triplexes were subsequently used to investigate the assembly of M-helical CA/D-pA and P-helical CA/L-pA fibers, respectively. For each of the right-handed CA/D-$pA_{160}$ and left-handed CA/L-$pA_{160}$ triplex systems, five systems containing 1–5 triplexes were constructed. The triplexes were placed in the simulation box with predefined dimensions using Packmol (version 21.2.0)[3] and subsequently solvated explicitly. All triplexes were initially oriented parallel to the (z)-axis. For systems containing multiple triplexes, the centers of neighboring triplexes were separated by 30 Å in the (xy)-plane to avoid direct intermolecular contacts at the beginning of the simulations.

A predefined number of $Mg^{2+}$ ions were introduced to achieve a final concentration of approximately 400 mM. The $Mg^{2+}$ ions were initially positioned at least 40 Å away from the triplexes to avoid direct contact with the CA/$pA_{160}$ structures. Chloride ions were subsequently added to neutralize the systems, followed by explicit solvation with Optimal Point Charge (OPC) water molecules. At the beginning of the MD simulations, the triplexes were restrained to allow the metal ions to become fully solvated and the surrounding water molecules to equilibrate before interacting with the triplexes. Detailed information on the constructed systems is summarized in **Table S2**.

**Table S2**. Summary of the detailed information of the constructed systems.

| N(Triplexes) | Box size ($Å^3$) | N (metal ions) |
| --- | --- | --- |
| 1 | $120 \times 120 \times 700$ | 1800 (400 mM) $Mg^{2+}$ |
| 2 | $160 \times 160 \times 700$ | 3200 (400 mM) $Mg^{2+}$ |
| 3 | $160 \times 160 \times 700$ | 3200 (400 mM) $Mg^{2+}$ |
| 4 | $180 \times 180 \times 700$ | 4000 (400 mM) $Mg^{2+}$ |
| 5 | $180 \times 180 \times 700$ | 4000 (400 mM) $Mg^{2+}$ |
| 3 | $160 \times 160 \times 700$ | 400(50 mM) $Mg^{2+}$ |
| 3 | $160 \times 160 \times 700$ | 800(100 mM) $Mg^{2+}$ |
| 3 | $160 \times 160 \times 700$ | 1600(200 mM) $Mg^{2+}$ |
| 3 | $160 \times 160 \times 700$ | 2400(300 mM) $Mg^{2+}$ |

To examine the effect of $Mg^{2+}$ concentration on the assembly of M-helical CA/D-$pA_{160}$ and P-helical CA/L-$pA_{160}$ fibers, we varied the $Mg^{2+}$ concentrations from 50 to 300 mM (50, 100, 200, and 300 mM) in systems containing three CA/$pA_{160}$ triplexes (**Figure S8**). The system-construction workflow was identical to that described above. 50 ns MD simulations were performed for each system. Stable supramolecular helices were observed for both right-handed CA/D-$pA_{160}$ and left-handed CA/L-$pA_{160}$ triplexes at $Mg^{2+}$ concentrations above 100 mM, whereas no stable supramolecular helices formed at 50 mM $Mg^{2+}$.

#### C. General molecular dynamics simulations

The $pA_{160}$ strands were modeled using the AMBER OL21 DNA force field[4-6], while CA molecules were described using the second-generation General Amber Force Field (GAFF2)[7]. Explicit solvation was described using the OPC water model[8] with compatible Li/Merz ion parameters[9]. For CA, atomic partial charges were assigned using restrained electrostatic potential (RESP) charges[10], calculated with Gaussian 09 at the restricted Hartree–Fock (RHF)/6-31G* level[11]. The resulting molecular parameters were subsequently processed using AmberTools (version 25.3.0)[12] and ParmEd (version 4.3.0)[13] to generate the topology and parameter files (i.e., *prepi* and *frcmod* files) required for the MD simulations.

The constructed initial models were first energy-minimized using the steepest-descent algorithm, with positional restraints applied to the $CA/pA_{160}$ triplexes. The systems were subsequently relaxed under the isothermal–isobaric (NPT) ensemble for 5 ns while maintaining the positional restraints on the triplexes. This short relaxation calculations were performed to establish a well-relaxed solvent environment around the $CA/pA_{160}$ triplexes and to allow the metal ions to become fully solvated. The equilibrated systems were then subjected to production MD simulations under the NPT ensemble. Coordinates were saved every 50 ps in compressed XTC format for subsequent structural and dynamical analyses.

In the present MD simulations, the temperature was maintained at 298 K using the velocity-rescaling thermostat with a coupling time constant of 1.0 ps. Pressure was maintained at 1 bar using the C-rescale barostat with isotropic pressure coupling and a relaxation time of 5.0 ps. Initial velocities were assigned according to a Maxwell–Boltzmann distribution at 298 K. A time step of 2 fs was used for all simulations. In both the solute and solvent, bonds involving hydrogen atoms were constrained using the LINCS algorithm[14]. Long-range electrostatic interactions were treated using the particle-mesh Ewald (PME) method[15]. Coulomb and van der Waals interactions were truncated at 1.2 nm. The van der Waals interactions were smoothly switched off between 1.0 and 1.2 nm using a force-switch function, and analytical long-range dispersion corrections were applied to both the energy and pressure. Periodic boundary conditions were applied in all three dimensions. All MD simulations were performed using GROMACS (version 2026.1)[16]. Visual Molecular Dynamics (VMD, version 1.9)[17] was used for trajectory visualization and in some of the structural analysis.

#### D. Trajectory analysis and structural analysis

Trajectory processing and quantitative analyses were carried out using MDAnalysis (version 2.10.0)[18]. To quantitatively characterize the helical properties of the M-helical $CA/D\text{-}pA_{160}$ and P-helical $CA/L\text{-}pA_{160}$ fibers, a segmented fitting algorithm combining principal component analysis (PCA) and cylindrical least-squares optimization was developed. The trajectory analysis and mathematical derivation were performed according to the following procedures.

The central axis of each triplex should be firstly determined. For each stacked hexad layer, the coordinates of all heavy atoms from the three pA bases in the $CA/pA_{160}$ triplex were extracted and averaged to obtain a representative point for that layer. The representative points along the $CA/pA_{160}$ fiber were then used to define its helical axis, corresponding to the red line representing the central axis of the helical cylinder (see the left panel of the figure in this section). To minimize the influence of global bending on the characterization of local structure, each $CA/pA_{160}$ triplex within the $CA/pA_{160}$ fibers was divided into multiple segments along its helical direction. Each segment consisted of 10 consecutive hexad layers. Thus, the 10 representative points along the helical axis within each segment were grouped together and used to fit the local central axis of that segment.

For each segment, principal component analysis (PCA) was performed based on the obtained representative axis points above. The first principal component vector was used as the initial estimate of the local helical axis direction, while the centroid of the point cloud was taken as the initial reference point on the axis. Subsequently, the axis direction vector and reference point were optimized by fitting the axis points to a cylindrical surface through least-squares minimization. The objective function was defined as the deviation between the radial distances of individual points and their mean value.

For each fitted segment, an orthogonal local coordinate system (x,y,z) was constructed. The z-axis was defined as the optimized local helical axis vector, and the origin was set to the optimized reference point on the axis. The x-axis was selected as an arbitrary unit vector perpendicular to z, and the y-axis was subsequently determined by the cross product: $\mathbf{y} = \mathbf{z} \times \mathbf{x}$. The coordinates of each point in the point cloud were then transformed into this local coordinate system. Specifically, for a displacement vector $\boldsymbol{d_i} = \boldsymbol{r_i} - \boldsymbol{p_0}$, where $r_i$ represents the position of the i-th point and $p_0$ denotes the optimized reference point, the local coordinates were obtained by projection onto the three basis vectors:

$$r_x = \boldsymbol{d_i} \cdot \mathbf{x}, r_y = \boldsymbol{d_i} \cdot \mathbf{y}, dh = \boldsymbol{d_i} \cdot \mathbf{z}$$

The corresponding cylindrical coordinates were calculated as:

$$r = \sqrt{r_x^2 + r_y^2}, \theta = arctan \, {}^{r_y}/_{r_x}$$

where $r$ denotes the radial distance from the local helical axis and $\theta$ represents the azimuthal angle. The helical parameters were subsequently extracted by fitting the axial displacement $dh$ as a function of the azimuthal angle $\theta$ using linear regression:

$$dh = k \cdot \theta$$

where $k$ corresponds to the axial rise per radian of rotation. The structural parameters were calculated for each trajectory frame and segment, and the final ensemble-averaged values were obtained as:

$$R = \langle r \rangle, Pitch = \langle 2\pi |k| \rangle, \alpha = \left\langle arctan \frac{|k|}{R} \right\rangle$$

where $R$ is the helical radius, $Pitch$ is the helical pitch, and $\alpha$ is the helical angle.

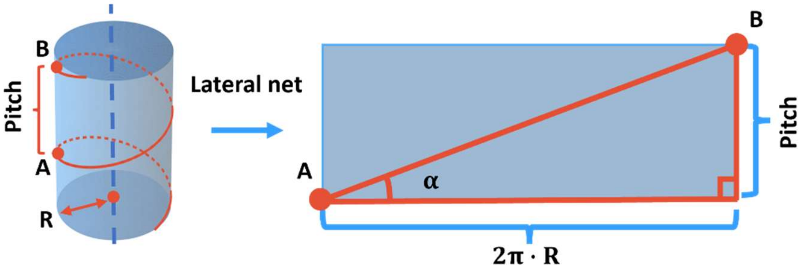


Clearly, a quantitative relationship among the three parameters can be derived as:

$$\tan \alpha = {}^{Pitch}/_{2\pi R}$$

Over 1,000 frames extracted from the last 50 ns of the 150 ns trajectories were submitted for the calculations of helical parameters. Our results demonstrate that increasing the number of $CA/pA_{160}$ triplexes incorporated into a single $CA/pA_{160}$ fiber leads to a decrease of the screw angle ($\alpha$) and an increase of the helical radius ($R$), while the helical pitch remains essentially unchanged. These observations are consistent with the quantitative relationship described above.

#### E. Density distribution of $Mg^{2+}$ around the CA/pA triplex

To calculate the three-dimensional density distribution of $Mg^{2+}$ around the CA/pA triplex, two short CA/pA triplexes, namely, right-handed $CA/D\text{-}pA_{60}$ and left-handed $CA/L\text{-}pA_{60}$ triplex systems, were constructed to save the computational power. For both right-handed $CA/D\text{-}pA_{60}$ and left-handed $CA/L\text{-}pA_{60}$ triplex systems, the triplex was placed at the center of a rectangular simulation box with dimensions of 100 × 100 ×350 $Å^3$, with its helical axis aligned along the z-direction. The $CA/pA_{60}$ triplex was solvated with 625 $Mg^{2+}$ ions, 1,073 $Cl^-$ ions, and 84,000 water molecules, corresponding to a bulk $Mg^{2+}$ concentration of approximately 400 mM. The constructed systems were first energy-minimized, followed by a 5 ns relaxation simulation under the NPT ensemble. Positional restraints were applied to the heavy atoms of the triplexes throughout the equilibration.

Subsequently, a representative conformation with a nearly straight helical axis was selected, and the simulation system was reconstructed following the same procedure described above. The reconstructed system was first energy-minimized and then subjected to production MD simulations under the NPT ensemble for 500 ns. Note that a longer MD simulation trajectory here would be beneficial for data collection and the further calculations of the $Mg^{2+}$ density distribution. The obtained trajectory (20000 frames in total) was used to calculate the three-dimensional $Mg^{2+}$ density distribution around the $CA/pA_{60}$ triplex. Positional restraints were maintained throughout the simulations to preserve the nearly straight helical conformation with its axis aligned along the z-direction, thereby facilitating the calculation of the three-dimensional density distribution.

The resulting trajectories were analyzed using MDAnalysis to calculate the spatial density distribution of $Mg^{2+}$ ions. A local Cartesian coordinate system was defined for each adenine base using the N9 atom as the reference point. The N9 atom was set as the origin, and the local z-axis was aligned with the global z-axis. The local x-axis was defined as the vector pointing from the center of mass of the adenine base plane toward the N9 atom, followed by orthogonalization with respect to the z-axis. The local y-axis was then defined by the cross product of the local z- and x-axes, i.e., $\mathbf{y} = \mathbf{z} \times \mathbf{x}$. $Mg^{2+}$ ions located within 18 Å of the triplex helical axis were assigned to their nearest N9 atom. To minimize end effects, only $Mg^{2+}$ ions located within the central 60 Å region of the CA/pA triplex, corresponding to approximately 20 consecutive hexad layers, were included in the analysis. For each $Mg^{2+}$ ion included in the analysis, its position vector was transformed into the local Cartesian coordinate system associated with the nearest N9 atom.

Because the N9 positions and the local Cartesian coordinate systems defined for individual adenine bases may deviate slightly from the ideal helical geometry during the MD simulations, the N9 positions of the triplex were first fitted to the corresponding ideal helix. The position vectors of the $Mg^{2+}$ ions were then reconstructed relative to the fitted N9 positions and their associated local coordinate systems. The three-dimensional spatial probability density distribution of $Mg^{2+}$ ions was subsequently calculated using kernel density estimation (KDE) to identify regions of high ion occupancy. In the calculations of the two-dimensional spatial probability density of $Mg^{2+}$ ions, a thin cylindrical slice with a height of 0.1 Å was defined from the adenine-

CA hexad plane of the triplex, and $Mg^{2+}$ ions within this slice were projected onto the corresponding (xy)-plane. The two-dimensional spatial probability density of $Mg^{2+}$ ions was then calculated from the resulting (x,y) coordinates of $Mg^{2+}$ ions using Gaussian kernel density estimation. The resulting $Mg^{2+}$ spatial density distributions are presented in the main text.

#### F. Continuous time correlation function and binding lifetime for $Mg^{2+}$ with triplexes

The assembly of M-helical CA/D-pA and P-helical CA/L-pA fibers is mediated by the $Mg^{2+}$ ions, which implies that the residence time of $Mg^{2+}$ ions on the CA/pA triplexes is essential for the interactions between triplexes. To characterize the binding behavior of $Mg^{2+}$ ions to the triplexes, we calculated the time correlation function and binding lifetime for $Mg^{2+}$ with triplexes.

To investigate the binding behaviors of $Mg^{2+}$ ions onto the two parallel triplexes, and intertwined triplexes within the assembled fibers, systems containing two right-handed CA/D-$pA_{160}$ triplexes or two left-handed CA/L-$pA_{160}$ triplexes were constructed. For the two parallel triplexes, centers of the CA/pA triplexes were separated by 30 Å in the (xy)-plane to avoid direct intermolecular contacts at the beginning of the simulations. The previously obtained stable structures of M- and P-helical CA/pA fibers containing two left-handed or right-handed CA/L-$pA_{160}$ triplexes, respectively, were adopted here as the starting configurations for the intertwined triplexes. In each of these four systems, the constructed two CA/pA triplexes were first placed and restrained at the center of a rectangular simulation box with dimensions of $160 \times 160 \times 700$ Å$^3$. The constructed systems were then solvated with approximately 410,000 water molecules, 3,200 $Mg^{2+}$ and 5,446 $Cl^-$ ions, resulting in a bulk $Mg^{2+}$ concentration of approximately 400 mM. The water molecules and ions were first randomly distributed in the simulation box, and were allowed to move freely, whereas the triplexes were restrained at their prescribed positions during the whole MD simulation process. 100 ns MD simulations were performed for each of these four systems. To analyze the binding behaviors of $Mg^{2+}$ ions to an isolated CA/pA triplex, a right-handed CA/L-$pA_{60}$ triplex or a left-handed CA/D-$pA_{60}$ triplex were constructed. Note that a short CA/pA triplex containing fewer hexads were adopted here to save computational calculations, but it will not change the final assessments of the time correlation function and binding lifetime for $Mg^{2+}$ with an isolated CA/pA triplex. In each system, the triplex was positioned at the center of a rectangular simulation box with dimensions of 100 × 100 × 350 $Å^3$. Each $CA/pA_{60}$ triplex was solvated with approximately 84,000 water molecules, 625 $Mg^{2+}$ and 1,073 $Cl^-$ ions, giving a bulk $Mg^{2+}$ concentration of approximately 400 mM. 100 ns MD trajectory was used for the calculations of the time correlation function and binding lifetime for $Mg^{2+}$ with isolated CA/pA triplexes.

The obtained trajectories were analyzed using MDAnalysis. Before evaluating the binding events, we need to identify the $Mg^{2+}$ ions that are coordinated with CA/pA triplexes. For each trajectory frame, $Mg^{2+}$ ions located within $r_{cut} = 6.0\ Å$ of the atoms of the triplex were identified as “bound” state. If one $Mg^{2+}$ ion binds to single triplex, then this $Mg^{2+}$ ion will be classified as “isolated bound”; if one $Mg^{2+}$ ion binds to two neighboring triplexes, i.e., locating with $r_{cut} = 6.0\ Å$ of the atoms of the two neighboring triplexes, this $Mg^{2+}$ ion will be classified as “bridged bound”.

During the calculations, the positions of $Mg^{2+}$ ions may fluctuate transiently around the binding sites. Such short-lived positional fluctuations could lead to the same binding event being incorrectly counted as multiple separate events. To avoid potential misidentification caused by transient positional fluctuations, a continuity criterion was introduced to identify and classify binding events.

For an $Mg^{2+}$ ion participating in an active binding event, the instantaneous position was compared with the averaged position of this ion during the current event. The event was considered to remain continuous when the ion satisfied both the aforementioned cutoff-based binding criterion and

$$|r(t) - \bar{r}| \leq d_{max},$$

where $r(t)$ is the instantaneous position of $Mg^{2+}$ ion, $\bar{r}$ is its averaged position within the current event, and $d_{max} = 1.0\ Å$ is the maximum allowed positional displacement during the transient positional fluctuations. To account for transient positional fluctuations, if an $Mg^{2+}$ ion left the “bound” state for no more than two consecutive frames and subsequently returned to the “bound” state within the same trajectory, these transient frames were not classified as a “free” state. The corresponding binding period was therefore counted as a single continuous binding event. If the interruption persisted for more than two consecutive frames, the previous binding event was terminated. A new event was then initiated when the $Mg^{2+}$ ion subsequently satisfied the aforementioned cutoff-based binding criterion. The duration time for each binding event will be recorded for the calculations of correlation function and lifetime.

The lifetime of $Mg^{2+}$ binding was characterized using a continuous time correlation function[19]. For each binding mode, an indicator function $h(t)$ was defined as

$$h(t) = \begin{cases} 1\,, \text{ If } \mathrm{Mg}^{2+} \text{ ion belongs to an active binding event at time } t. \\ 0\,, \text{otherwise.} \end{cases}$$

The correlation function was calculated as,

$$C(t) = \frac{\langle h(0)h(t) \rangle}{\langle h \rangle}$$

Note that the binding states at these two time points must belong to the same continuous binding event. The $C(t)$ curve derived from the calculations is presented in the **Figure S10**. The binding lifetime $\tau$ was obtained from the integral of the correlation function

$$\tau = \int_0^{\infty} C(t)dt.$$

The obtained binding time values results are presented in the main text and **Figure S10** of the supporting information.

#### G. Free energy calculations for the rotation of two CA/pA triplexes

The free-energy landscape of the relative rotation between two CA/pA triplexes was calculated using umbrella sampling. A system containing two right-handed CA/D-$pA_{20}$ or left-handed CA/L-$pA_{20}$ triplexes was constructed. The two triplexes were placed in a rectangular simulation box with dimensions of $100 \times 100 \times 120$ $Å^3$ and solvated with 220 $Mg^{2+}$ ions, 326 $Cl^-$ ions, and 28,000 water molecules, corresponding to a bulk $Mg^{2+}$ concentration of approximately 400 mM. The constructed systems were first energy-minimized and subsequently equilibrated under the NPT ensemble. The equilibrated conformations were then used as the starting structures for the free-energy calculations. All umbrella-sampling simulations were performed using GROMACS (version 2025.1) patched with PLUMED (version 2.10.0)[20], and the resulting free-energy profiles were analyzed using WHAM (version 2.1.1).

The relative orientation of the two CA/$pA_{20}$ triplexes, defined as the angle between their helical axes (i.e., interaxial angle), was used as the collective variable (CV) for the free-energy calculations. The helical-axis angle was calculated using PLUMED. To facilitate the determination of the helical axes, each triplex was divided into four segments containing an equal number of consecutive hexad layers. For each segment, the center of all heavy atoms from the adenine bases within the corresponding hexad layer was calculated to obtain a representative point along the helical axis. The vectors connecting adjacent representative points were then determined, and the three resulting vectors were averaged to obtain the overall direction vector of each triplex. The angle between the direction vectors of the two triplexes was subsequently used as the CV, characterizing their relative helical-axis orientation.

Umbrella sampling windows were generated by varying the helical-axis angle between the two $CA/pA_{20}$ triplexes, with a window spacing of 1.5°. A harmonic restraint with a force constant of 2000 $kJ\ mol^{-1}\ rad^{-2}$ was applied to the helical-axis angle in each window. The instantaneous CV values were recorded every 100 simulation steps in the COLVAR files using PLUMED. The remaining MD simulation parameters were identical to those described above. Each umbrella window was simulated for 40,000,000 steps, corresponding to 80 ns. The resulting biased trajectories and restraint potentials were subsequently analyzed using the WHAM method to reconstruct the unbiased free-energy profile as a function of the helical-axis angle. The resulting free-energy landscapes are presented in the main text.

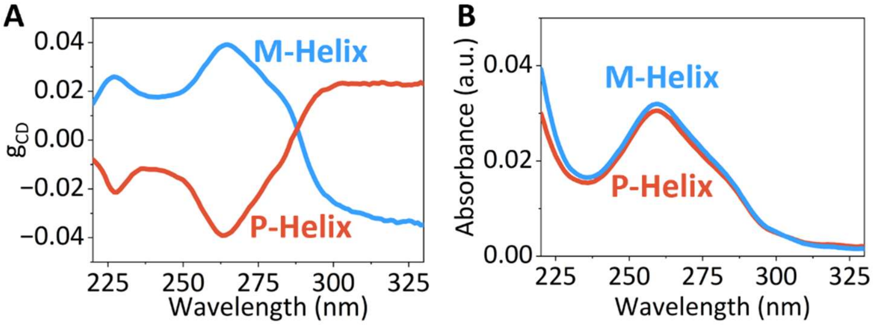


**Figure S1.** (**A**) Dissymmetry factor ($g_{CD}$) and (**B**) UV-Vis absorption spectra of M-helical CA/D-$pA_{20}$ (blue curve) and P-helical CA/L-$pA_{20}$ (red curve) fibers.

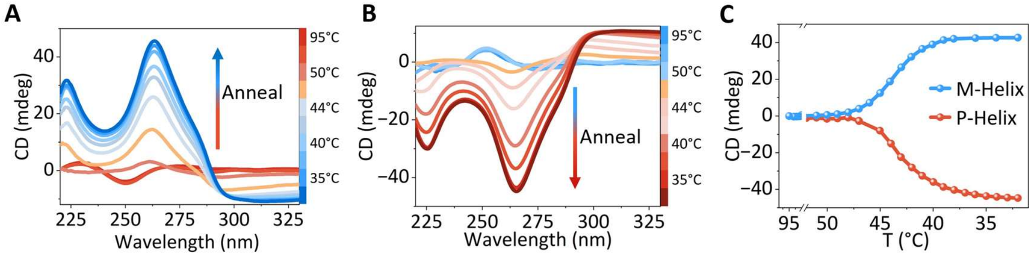


**Figure S2**. Temperature-dependent CD spectra during annealing (**A**) D-$pA_{20}$ with CA and $Mg^{2+}$ (the process to prepare M-helical CA/D-$pA_{20}$ fibers) and (**B**) L-$pA_{20}$ with CA and $Mg^{2+}$ (the process to prepare P-helical CA/L-$pA_{20}$ fibers). (**C**) Temperature-dependent CD intensity at 265 nm during annealing D-$pA_{20}$ (blue curve) and L-$pA_{20}$ (red curve) with CA and $Mg^{2+}$.

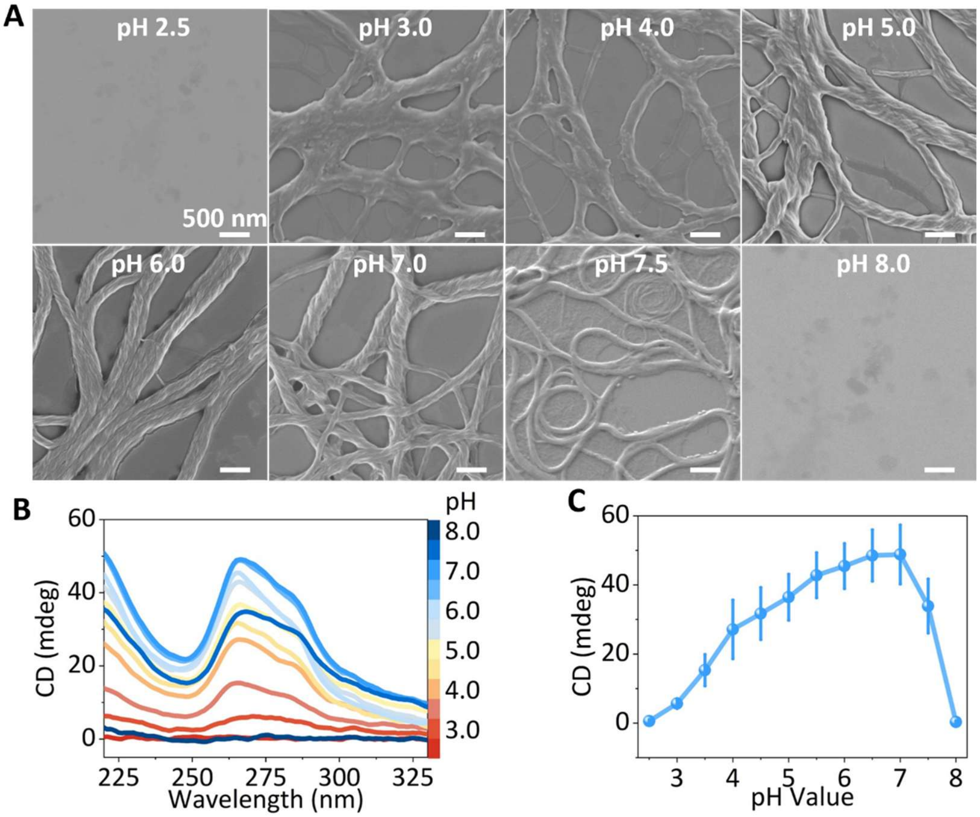


**Figure S3.** Effect of pH on the assembly of M-helical CA/D-$pA_{20}$ fibers. (**A**) SEM images and (**B**) CD spectra of M-helical CA/D-$pA_{20}$ fibers assembled at various pH conditions. (**C**) CD intensity at 265 nm for M-helical CA/D-$pA_{20}$ fibers assembled at various pH conditions (N = 3).

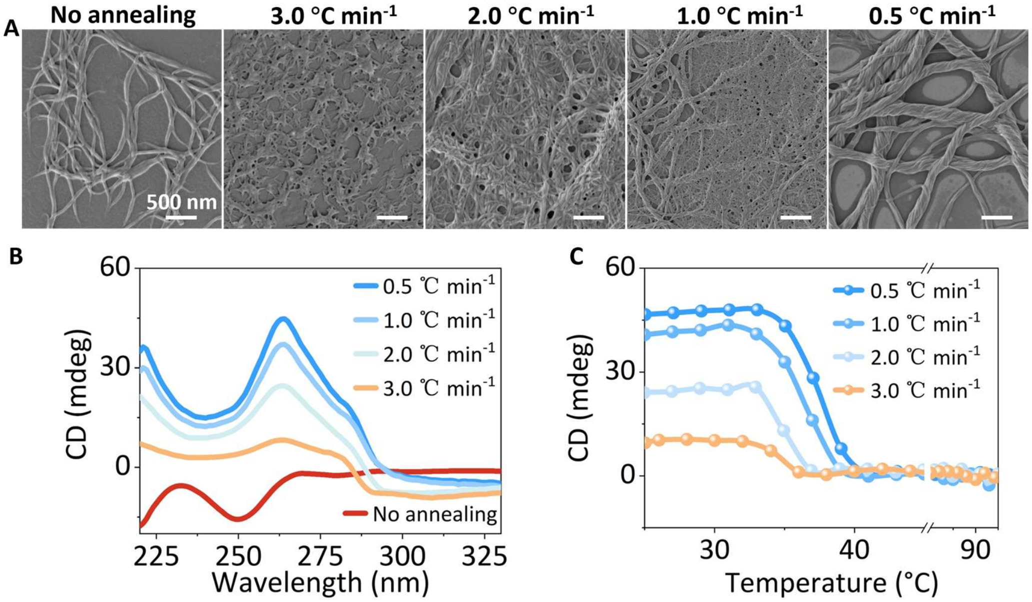


**Figure S4.** Effect of cooling rates on the assembly of M-helical CA/D-$pA_{20}$ fibers. (**A**) SEM images and (**B**) CD spectra of the samples prepared at the cooling rates of 3.0 ℃ min$^{-1}$, 2.0 ℃ min$^{-1}$, 1.0 ℃ min$^{-1}$ and 0.5 ℃ min$^{-1}$. (**C**) Temperature-dependent CD intensity at 265 nm during annealing D-$pA_{20}$ with CA and $Mg^{2+}$ at different cooling rates.

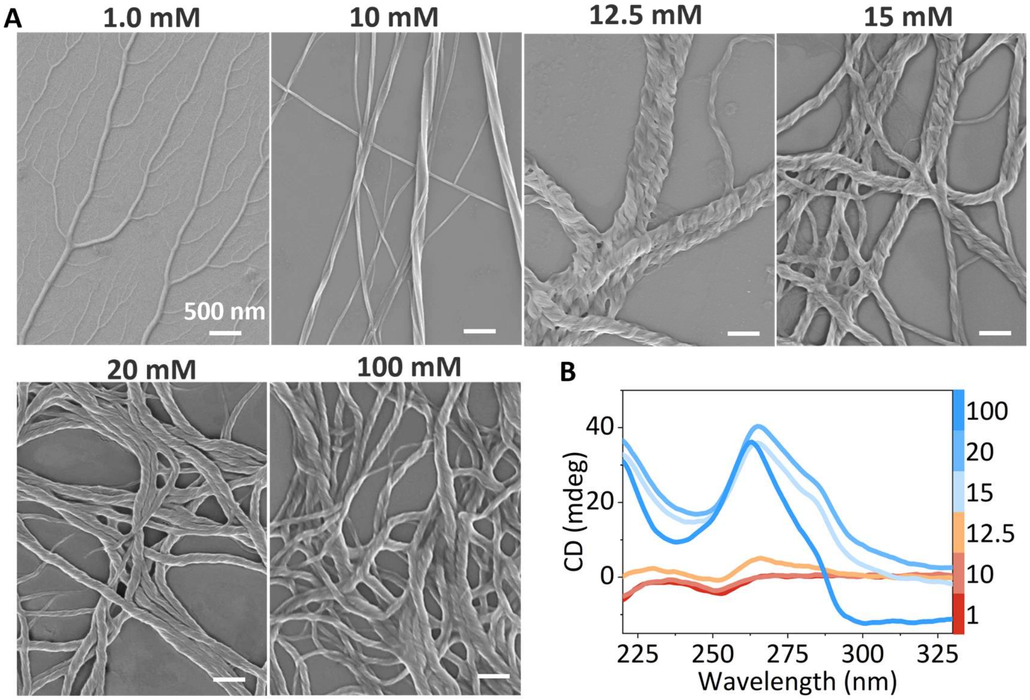


**Figure S5.** Effect of $Mg^{2+}$ concentrations on the assembly of M-helical CA/D-$pA_{20}$ fibers. (**A**) SEM images and (**B**) CD spectra of the samples prepared at different concentrations of $Mg^{2+}$.

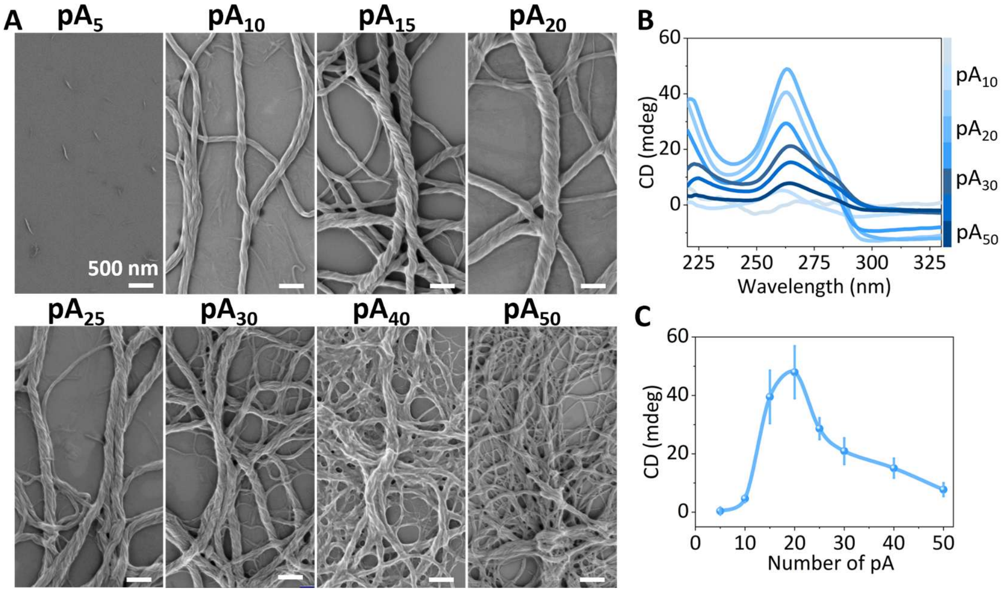


**Figure S6.** Effect of pA lengths on the assembly of M-helical CA/D-pA fibers. (**A**) SEM images, (**B**) CD spectra and (**C**) CD intensity at 265 nm (N = 3) of the samples prepared using pA strands of different lengths.

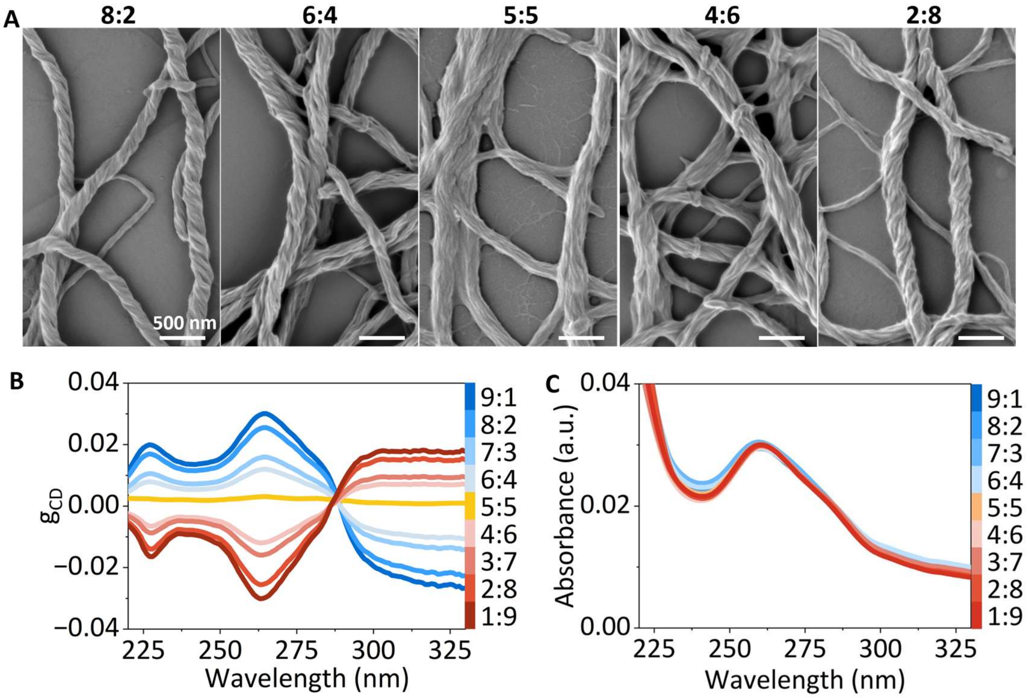


**Figure S7.** (**A**) SEM images, (**B**) $g_{CD}$ spectra and (**C**) UV-Vis absorption spectra of fibers prepared with the mixture of D-$pA_{20}$ and L-$pA_{20}$ at D-$pA_{20}$:L-$pA_{20}$ molar ratios of 9:1, 8:2, 7:3, 6:4, 5:5, 4:6, 3:7, 2:8 and 1:9.

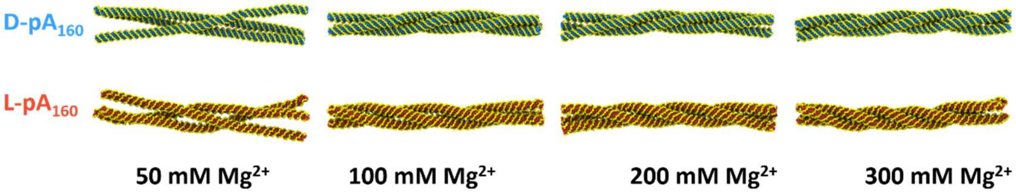


**Figure S8**. Effect of $Mg^{2+}$ concentrations on the assembly of M-helical CA/D-$pA_{160}$ (top) and P-helical CA/L-$pA_{160}$ fibers (bottom). The depicted structures are derived based on 50 ns MD simulations.

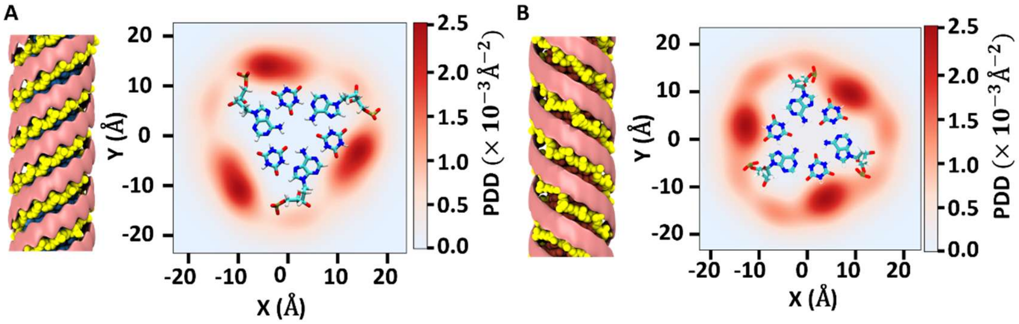


**Figure S9.** Two-dimensional probability density distributions (PDD) of $Mg^{2+}$ ions in (**A**, right) the adenine-CA hexad plane of the right-handed CA/D-$pA_{60}$ and (**B**, right) the left-handed CA/L-$pA_{60}$ triplex, which were calculated using Gaussian kernel density estimation (KDE) from $Mg^{2+}$ ions located within a 0.1 Å-thick cylindrical slice perpendicular to the helical axis. Left in each panel: the isosurfaces of three-dimensional spatial density distributions of $Mg^{2+}$ ions around the right-handed CA/D-$pA_{60}$ and left-handed CA/L-$pA_{60}$ triplex with an isovalue at a relative density level of 0.85, normalized to the maximum density. Three-dimensional spatial distributions of $Mg^{2+}$ ions were calculated from NPT molecular dynamics trajectories using a local Cartesian coordinate system defined for each adenine base and KDE.

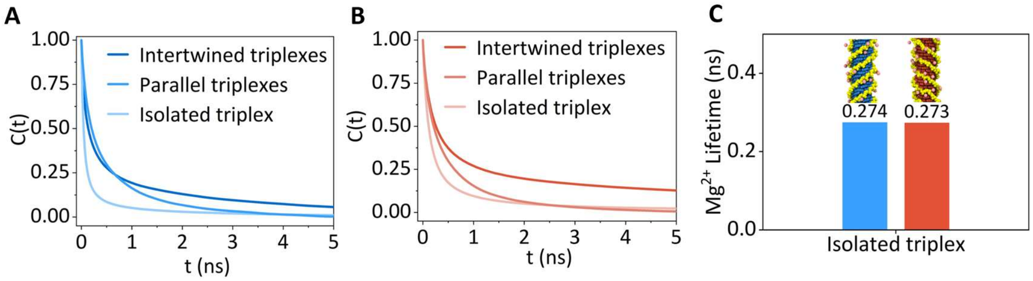


**Figure S10**. The correlation function $C(t)$ curves for $Mg^{2+}$ binding onto (**A**) the isolated CA/D-$pA_{60}$ triplex, two parallel CA/D-$pA_{160}$ triplexes, and two intertwined right-handed CA/D-$pA_{160}$, as well as (**B**) the CA/L-$pA_{60}$ triplex, two parallel CA/L-$pA_{160}$ triplexes, and two intertwined left-handed CA/L-$pA_{160}$ triplexes. “Isolated triplex” represents $Mg^{2+}$ that locates onto the isolated CA/D-$pA_{60}$ or the CA/L-$pA_{60}$ triplex, while “Parallel triplexes” and “Intertwined triplexes” represents the $Mg^{2+}$ that bridges the two parallel or intertwined neighboring CA/pA triplexes, i.e., the ridge–groove complementary interface. (**C**) Residence time (lifetime) of $Mg^{2+}$ in isolated CA/D-$pA_{60}$ and CA/D-$pA_{60}$ triplex.

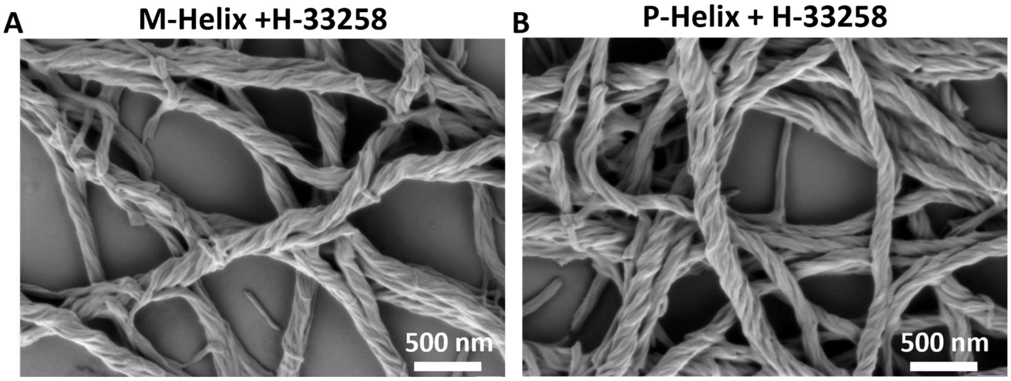


**Figure S11.** SEM images of (**A**) H-33258-intercalated M-helical CA/D-$pA_{20}$ fibers and (**B**) H-33258-intercalated P-helical CA/L-$pA_{20}$ fibers.

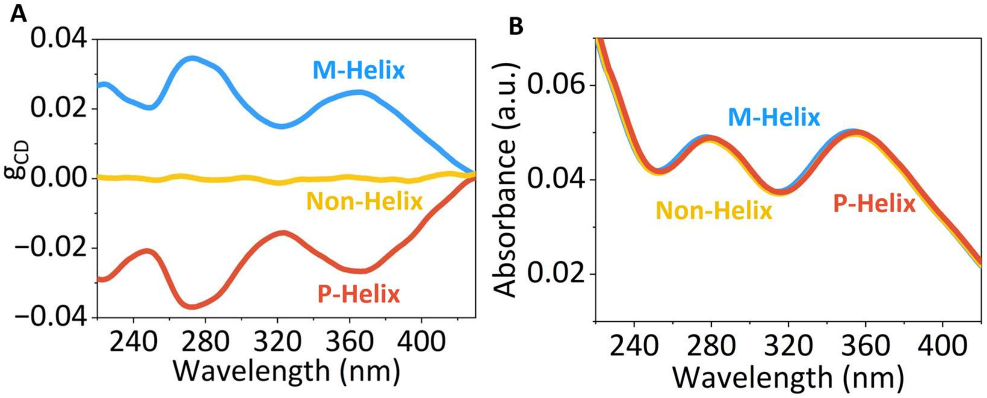


**Figure S12.** (**A**) Dissymmetry factor ($g_{CD}$) spectra and (**B**) UV-Vis absorption spectra of the H-33258-intercalated M-helical CA/D-$pA_{20}$ fibers (blue), M-helical CA/D-$pA_{20}$ fibers (red) and fibers prepared with the mixture of D-$pA_{20}$ and L-$pA_{20}$ at D-$pA_{20}$:L-$pA_{20}$ molar ratio of 5:5 (yellow curve).

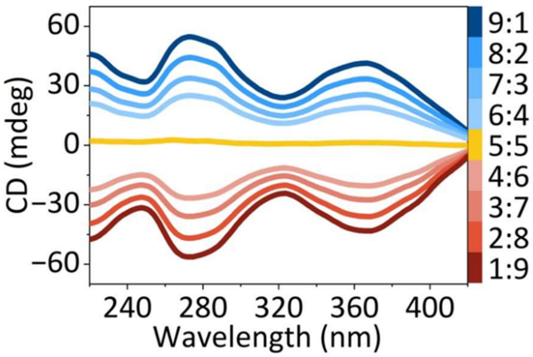



**Figure S13.** CD spectra of H-33258-intercalated fibers assembled using mixtures of D-$pA_{20}$ and L-$pA_{20}$ at D-$pA_{20}$:L-$pA_{20}$ molar ratios of 9:1, 8:2, 7:3, 6:4, 5:5, 4:6, 3:7, 2:8, and 1:9.

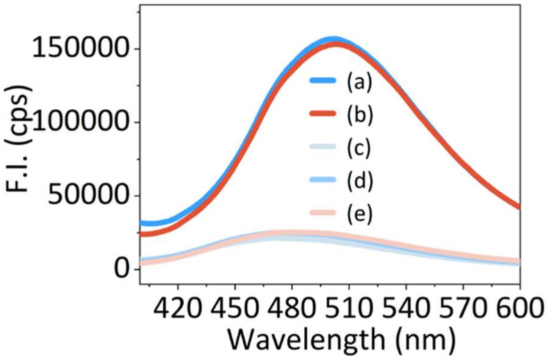


**Figure S14.** Fluorescence spectra of samples: (**a**) 100 μM H-33258 + M-helical CA/D-$pA_{20}$ fibers (concentration of D-$pA_{20}$: 10 μM); (**b**) 100 μM H-33258 + P-helical CA/L-$pA_{20}$ fibers (concentration of L-$pA_{20}$: 10 μM); (**c**) 100 μM H-33258; (**d**) 100 μM H-33258 + 10 μM D-$pA_{20}$; (**e**) 100 μM H-33258 + 10 μM L-$pA_{20}$.

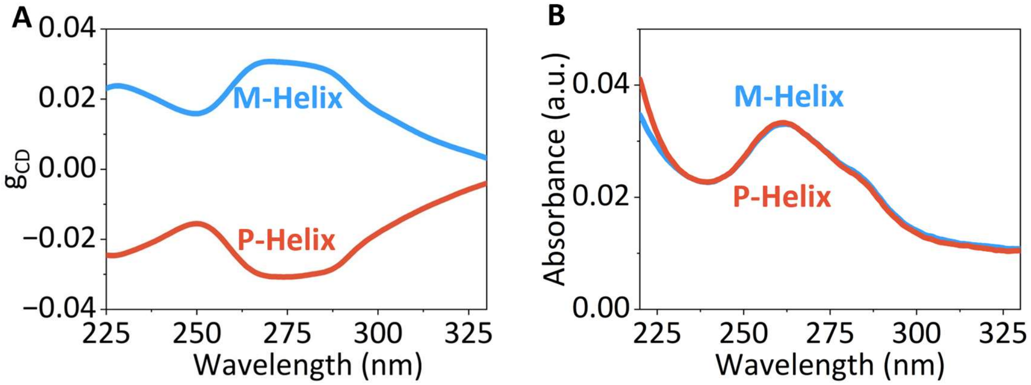


**Figure S15**. (**A**) Dissymmetry factor ($g_{CD}$) spectra and (**B**) UV-Vis absorption spectra of the hemin/G-quadruplex-modified M-helical CA/D-$pA_{20}$ (blue curve) and P-helical CA/L-$pA_{20}$ (red curve) fibers.

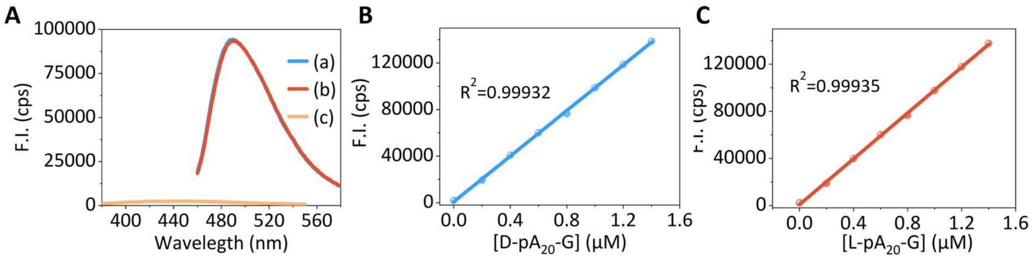


**Figure S16.** (**A**) Fluorescence spectra of: (**a**) 10 μM thioflavin T + G-quadruplex-modified M-helical CA/D-$pA_{20}$ fibers (concentration of D-DNA: 10 μM); (**b**) 10 μM thioflavin T + G-quadruplex-modified P-helical CA/L-$pA_{20}$ fibers (concentration of L-DNA: 10 μM); (**c**) 10 μM thioflavin T. (**B**) Linear relationship between the fluorescence intensity of thioflavin T (10 μM)/D-$pA_{20}$-G complex at 490 nm and the concentrations of D-$pA_{20}$-G (0, 0.2, 0.4, 0.6, 0.8, 1.0, 1.2 and 1.4 μM). (**C**) Linear relationship between the fluorescence intensity of thioflavin T (10 μM)/D-$pA_{20}$-G complex at 490 nm and the concentrations of L-$pA_{20}$-G (0, 0.2, 0.4, 0.6, 0.8, 1.0, 1.2 and 1.4 μM).

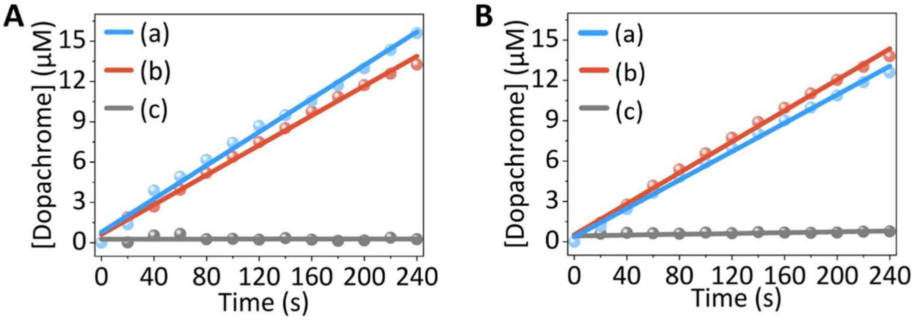


**Figure S17**. (A) Time-dependent concentration changes of dopachrome upon operating the hemin/D-$pA_{20}$-G-catalyzed $H_2O_2$ oxidation of D-DOPA (curve **a**) and L-DOPA (curve **b**), as compared with the control system lacking the D-DOPA and L-DOPA. (B) Time-dependent concentration changes of dopachrome upon operating the hemin/L-$pA_{20}$-G-catalyzed $H_2O_2$ oxidation of D-DOPA (curve **a**) and L-DOPA (curve **b**), as compared with the control system lacking the D-DOPA and L-DOPA.

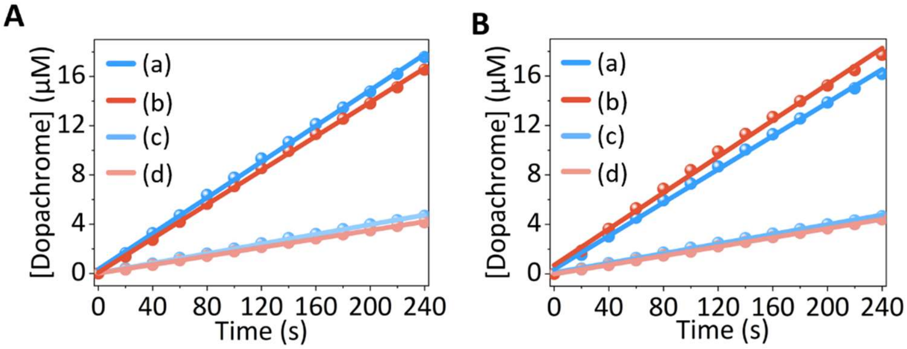


**Figure S18.** (**A**) Time-dependent concentration changes of dopachrome during $H_2O_2$ oxidation of D-DOPA (curve **a**, **c**) and L-DOPA (curve **b**, **d**), catalyzed by diffusional hemin/D-$pA_{20}$-G (curve **a**, **b**) and by diffusional hemin (curve **c**, **d**) in the presence of M-helical CA/D-$pA_{20}$ fibers. (**B**) Time-dependent concentration changes of dopachrome during $H_2O_2$ oxidation of D-DOPA (curve **a**, **c**) and L-DOPA (curve **b**, **d**), catalyzed by diffusional hemin/L-$pA_{20}$-G (curve **a**, **b**) and by diffusional hemin (curve **c**, **d**) in the presence of P-helical CA/L-$pA_{20}$ fibers.

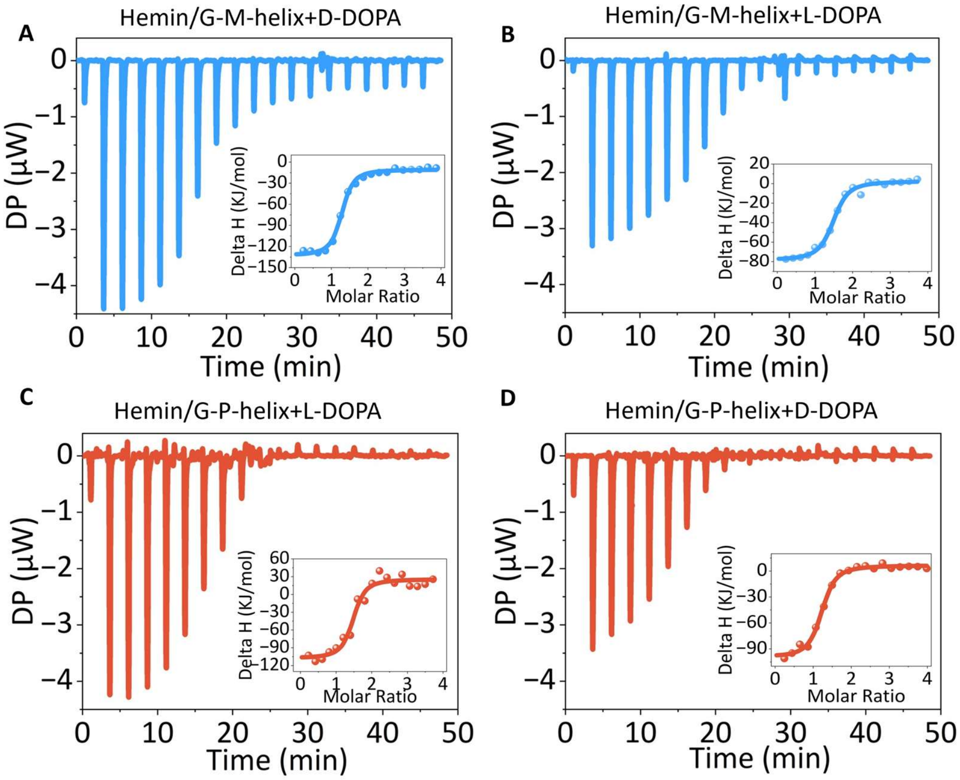


**Figure S19.** The raw calorimetric titration curves and the integrated curves (inset) by: (**A**) titrating 500 μM D-DOPA into 10 μM (total DNA) hemin/G-quadruplex-functionalized M-helical CA/D-$pA_{20}$ fibers; (**B**) titrating 500 μM L-DOPA into 10 μM (total DNA) hemin/G-quadruplex-functionalized M-helical CA/D-$pA_{20}$ fibers; (**C**) titrating 500 μM L-DOPA into 10 μM (total DNA) hemin/G-quadruplex-functionalized P-helical CA/L-$pA_{20}$ fibers; and (**D**) titrating 500 μM D-DOPA into 10 μM (total DNA) hemin/G-quadruplex-functionalized P-helical CA/L-$pA_{20}$ fibers.

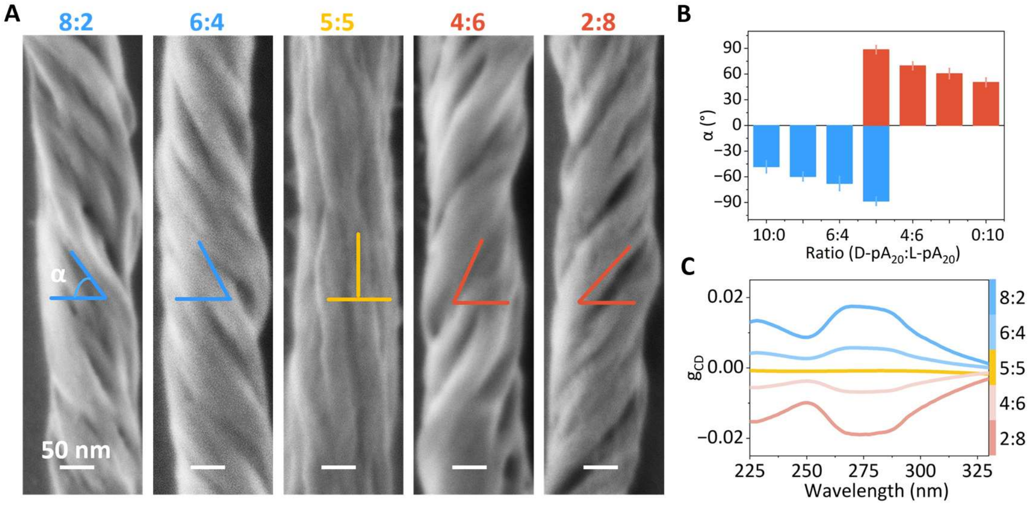


**Figure S20.** (**A**) SEM images, (**B**) screw angle and (**C**) $g_{CD}$ spectra of hemin/G-quadruplex-functionalized CA/$pA_{20}$ fibers assembled with varied D-$pA_{20}$:L-$pA_{20}$ molar ratios of 8:2, 6:4, 5:5, 4:6 and 2:8.

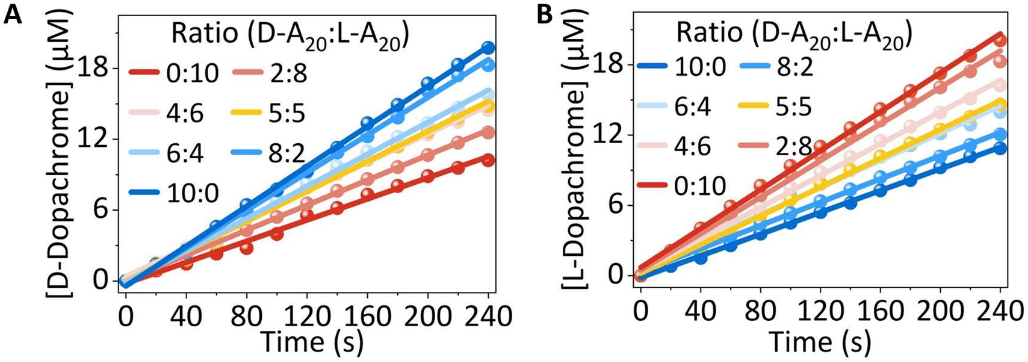


**Figure S21.** Time-dependent concentration changes of dopachrome during $H_2O_2$ oxidation of (**A**) D-DOPA and (**B**) L-DOPA, catalyzed by the hemin/G-quadruplex-modified fibers composed of variable ratios of D-$pA_{20}$ to L-$pA_{20}$ constituents (0:10, 1:9, 2:8, 3:7, 4:6, 5:5, 6:4, 7:3, 8:2, 9:1 and 10:0). Hemin, 20 μM; hemin/G-quadruplex-modified fibers, 1 μM (total DNA); DOPA (D- or L-), 50 μM; $H_2O_2$, 2 mM.

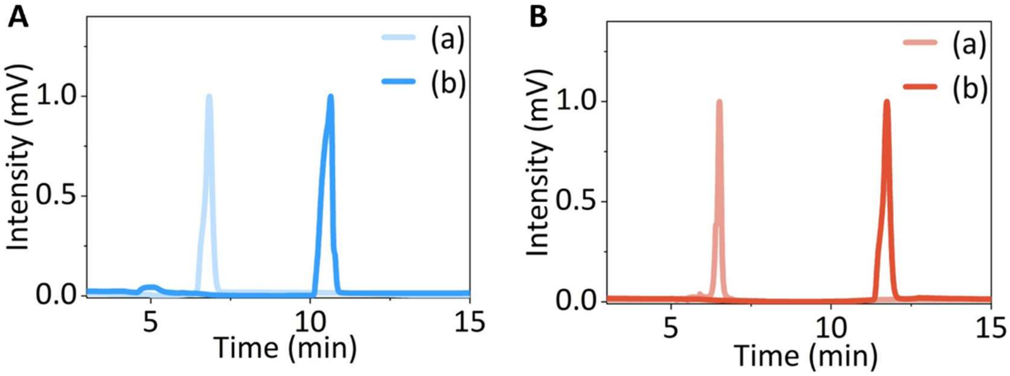



**Figure S22.** High-performance liquid chromatography (HPLC) chromatograms of (**A**) amino-modified D-$pA_{20}$ (curve **a**) and bpy-tethered D-$pA_{20}$ (curve **b**); (**B**) amino-modified L-$pA_{20}$ (curve **a**) and bpy-tethered L-$pA_{20}$ (curve **b**).

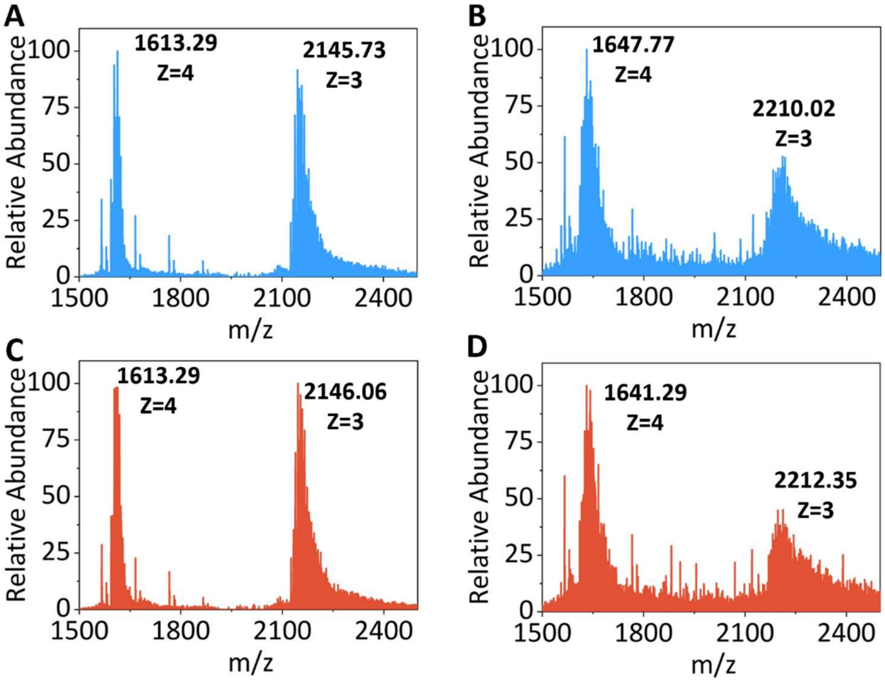


**Figure S23.** Electrospray-ionization mass spectrometry (ESI-MS) spectra of (**A**) amino-modified D-$pA_{20}$, (**B**) bpy-tethered D-$pA_{20}$, (**C**) amino-modified L-$pA_{20}$ and (**D**) bpy-tethered L-$pA_{20}$. Charge states ($z$ = 3, 4) are annotated on each peak.

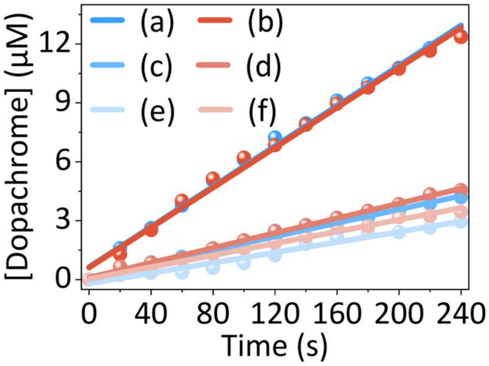


**Figure S24.** Time-dependent concentration changes of dopachrome during $H_2O_2$ oxidation of D-DOPA (curve **a**, **c**, **e**) and L-DOPA (curve **b**, **d**, **f**), catalyzed by $Cu^{2+}$/bpy complexes prepared at $Cu^{2+}$ to bpy molar ratios of 1:1 (curve **a**, **b**), 1:2 (curve **c**, **d**) and 1:3 (curve **e**, **f**).

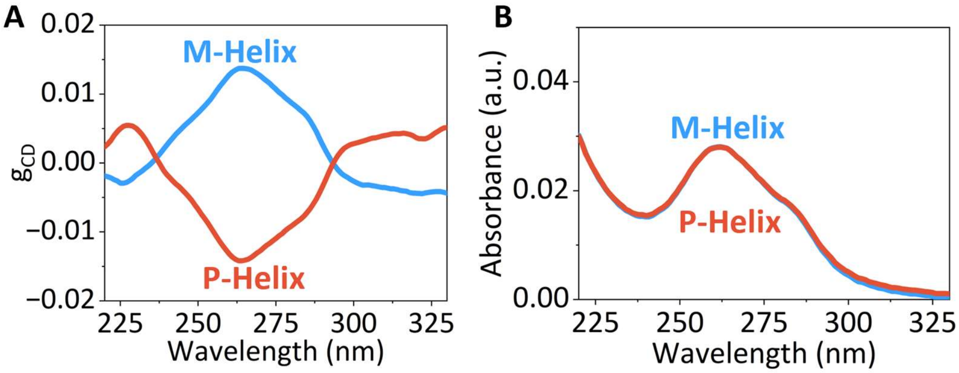


**Figure S25.** (**A**) Dissymmetry factor ($g_{CD}$) spectra and (**B**) UV-Vis absorption spectra of the $Cu^{2+}$/bpy-functionalized M-helical CA/D-$pA_{20}$ (blue curve) and P-helical CA/L-$pA_{20}$ fibers (red curve).

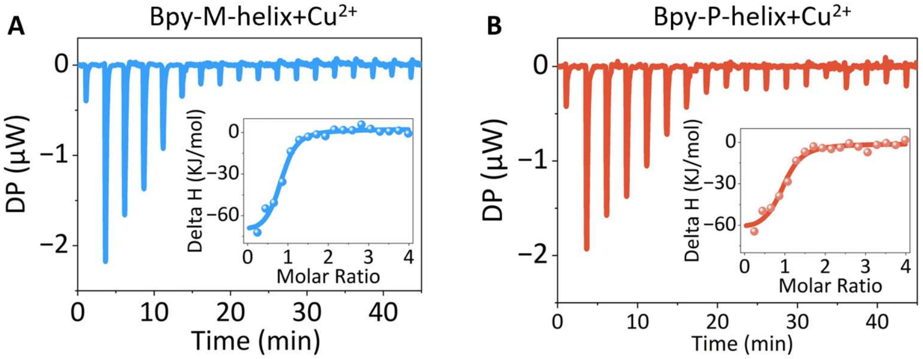


**Figure S26.** The raw calorimetric titration curves and the integrated curves (inset) by: titrating 500 μM $Cu^{2+}$ into (**A**) 10 μM (total DNA) bpy-modified M-helical fibers and (**B**) 10 μM (total DNA) bpy-modified P-helical fibers. The dissociation constants ($K_D$) for $Cu^{2+}$ binding to the bpy-modified M- and P-helical fibers were 645 ± 233 nM and 699 ± 299 nM, respectively.

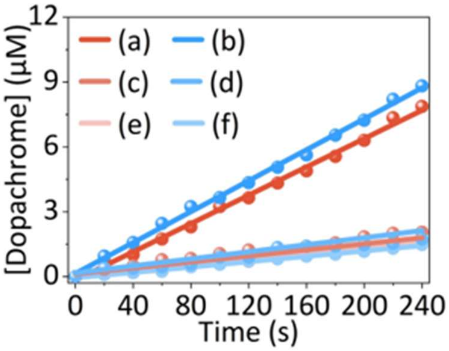


**Figure S27.** Time-dependent concentration changes of dopachrome during $H_2O_2$ oxidation of L-DOPA (curve **a**, **c**, **e**) and D-DOPA (curve **b**, **d**, **f**), catalyzed by diffusional $Cu^{2+}$/bpy complexes (curve **a**, **b**), diffusional bpy (curve **c**, **d**) and diffusional $Cu^{2+}$ (curve **e**, **f**).

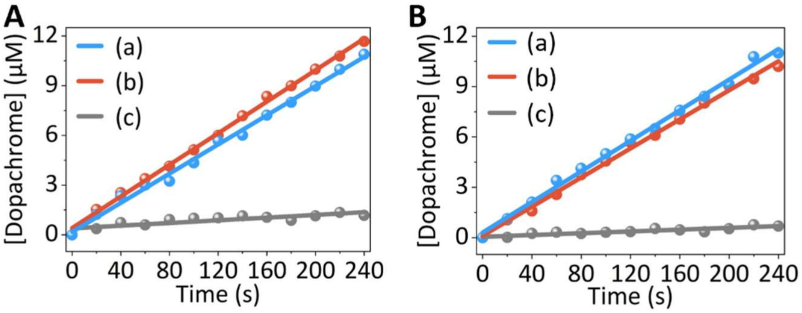


**Figure S28.** Time-dependent concentration changes of dopachrome during $H_2O_2$ oxidation of D-DOPA (curve **a**) and L-DOPA (curve **b**), catalyzed by (**A**) diffusional $Cu^{2+}$/D-p$A_{20}$-bpy complexes and (**B**) diffusional $Cu^{2+}$/L-p$A_{20}$-bpy complexes, as compared with the control system lacking any DOPA (curve **c**).

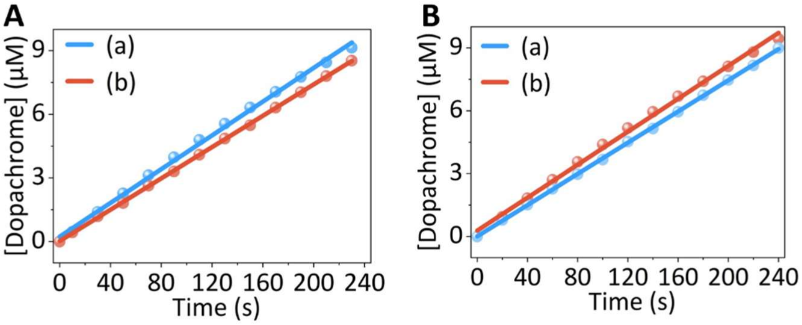


**Figure S29.** Time-dependent concentration changes of dopachrome during $H_2O_2$ oxidation of D-DOPA (curve **a**) and L-DOPA (curve **b**), catalyzed by diffusional $Cu^{2+}$/bpy complexes in the presence of (**A**) bare M-helical CA/D-$pA_{20}$ fibers and (**B**) bare P-helical CA/L-$pA_{20}$ fibers.

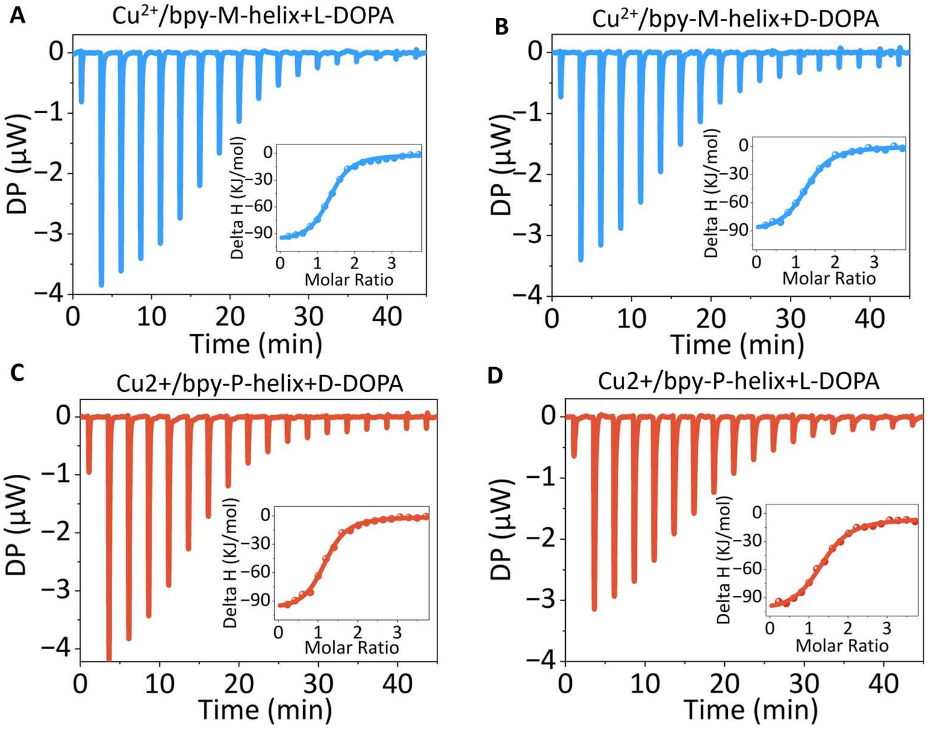


**Figure S30.** The raw calorimetric titration curves and the integrated curves (inset) by: (**A**) titrating 500 μM L-DOPA into 10 μM (total DNA) $Cu^{2+}$/bpy-functionalized M-helical CA/D-$pA_{20}$ fibers; (**B**) titrating 500 μM D-DOPA into 10 μM (total DNA) $Cu^{2+}$/bpy-functionalized M-helical CA/D-$pA_{20}$ fibers; (**C**) titrating 500 μM D-DOPA into 10 μM (total DNA) $Cu^{2+}$/bpy-functionalized P-helical CA/L-$pA_{20}$ fibers; and (**D**) titrating 500 μM L-DOPA into 10 μM (total DNA) $Cu^{2+}$/bpy-functionalized P-helical CA/L-$pA_{20}$ fibers.

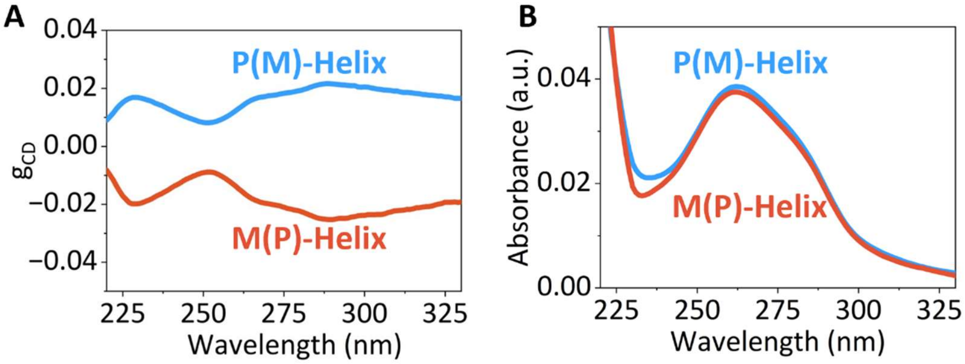


**Figure S31.** (**A**) Dissymmetry factor ($g_{CD}$) and (**B**) UV-Vis absorption spectra of P(M)-helical CA/D-$pA_{20}$ supercoiled fibers (blue curve) and M(P)-helical CA/D-$pA_{20}$ supercoiled fibers (red curve).

#### Helicity inversion in barcode-triggered formation and dissociation of supercoiled P(M)-helical fibers.

To further support the helicity inversion upon intertwining of the M-helical fibers modified with the palindromic $(AT)_2$ tether and formation of an intertwined helicity-concerted P(M) duplex structure consisting of an inner M-helical fiber and an outer intertwined P-helical fiber, we designed a light-responsive intertwined supramolecular P(M) structure undergoing light-stimulated transition between the P(M) duplex structure and the single M-helical fibers. The system is presented in **Figure S32A**. The D-$pA_{20}$ strands were functionalized with barcode tethers that included the palindromic domain $(AT)_2$. The barcode tethers were linked to the D-$pA_{20}$ using an *o*-nitrophenyl phosphate ester as photoresponsive caging unit. Annealing the D-$pA_{20}$ with CA in the presence of $Mg^{2+}$ resulted in the hierarchical assembly of the CA/D-$pA_{20}$ triplexes, their assembly into the M-helical CA/D-$pA_{20}$ fibers and the subsequent palindromic barcode-dictated helicity-inverted barcode-bridged supercoiled P(M)-helical CA/D-$pA_{20}$ fibers. The intertwined fibers were bridged by the photoresponsive palindromic barcode bridges. To visualize the formation of the supramolecular intertwined P(M)-helical CA/D-$pA_{20}$ fibers, the resulting frameworks were interacted with low concentrations of two different fluorophore-modified strands as optical tracers. One consisted of Cy5 (red)-modified D-$pT_{20}$ stands that hybridize with D-$pA_{20}$ domains of the P(M)-helical fibers, and the second one consists of Cy3 (blue)-modified Bs’ strands, complementary to the barcode strands, that hybridize with the barcode units associated with the P(M)-helical fibers. (Note that low concentrations (2 μM) of tracer were used to prohibit the perturbation of the intact helical structure of the fibers.) **Figure S32B**, **Panel I** depicts the confocal fluorescence microscopy images of the resulting fibers. The supercoiled P(M)-helical CA/D-$pA_{20}$ fiber show an overall right-handed helicity of the supercoiled framework (imaged by the red/blue channels). Photochemical cleavage of the o-nitrophenyl phosphate ester caging units ($\lambda = 365$ nm for 3 min, 30 mW $cm^{-2}$) resulted in the cleavage of the palindromic bridging barcodes, accompanied by the separation of the intertwined framework into the M-helical CA/D-$pA_{20}$ fibers, **Figure S32A**. The confocal fluorescence microscopy images of the photocleaved fiber framework are displayed in **Figure S32B**, **Panel II**. Fiber of lower width revealing Cy5 fluorescence was observed. Furthermore, the Cy3 fluorescence associated with the supercoiled frameworks fully disappeared. These results are consistent with the light-stimulated separation of the intertwined P(M) fiber into thinner M-helical CA/D-$pA_{20}$ fiber and with the separation of the Cy3 tracer from the framework. These results are further supported by CD measurements, **Figure S32C**. The CD spectrum of the intertwined P(M)-helical CA/D-$pA_{20}$ supercoiled fibers, curve (i), shows a substantially lower intensity as compared to the CD spectrum of the M-helical CA/D-$pA_{20}$ fibers, curve (ii). These results are consistent with the opposite helicity of the fibers comprising the P(M)-helical CA/D-$pA_{20}$ fibers. Moreover, **Figure S32D** depicts the CD intensity changes (at 265 nm) observed upon the light-stimulated cleavage of the P(M)-helical CA/D-$pA_{20}$ fiber to the pure M-helicity present in the M-helical CA/D-$pA_{20}$ fibers.

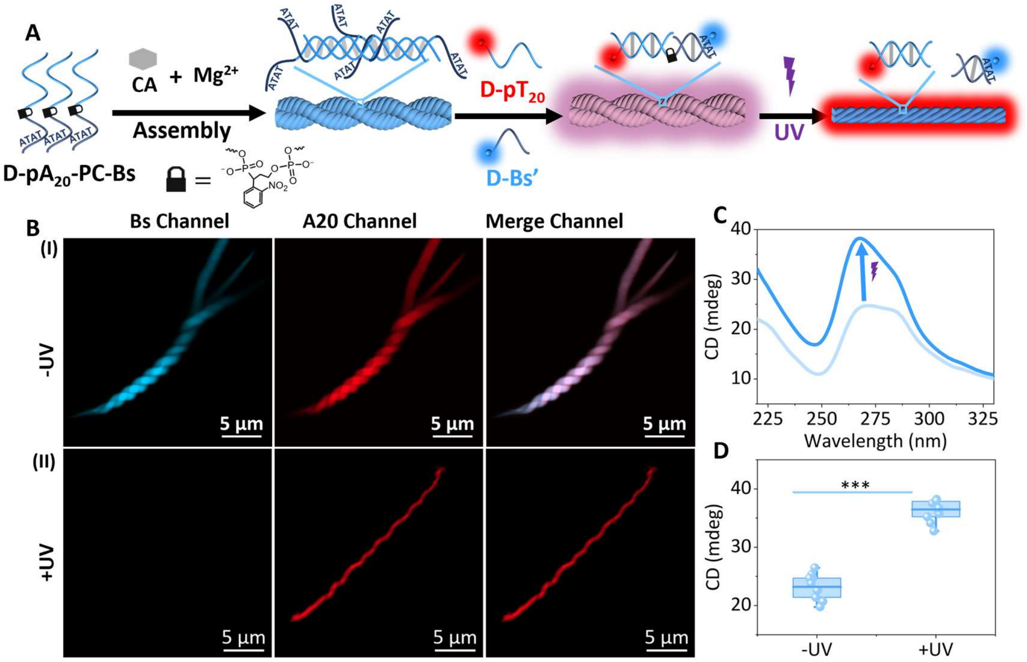


**Figure S32**. (**A**) Schematic assembly of photoresponsive helicity-inverted P(M)-helical CA/D-$pA_{20}$ fibers, their modification with fluorophore-labeled tracers and the photochemical uncaging of the P(M)-helical fibers and their transition to the M-helical CA/D-$pA_{20}$ fibers. (**B**) Confocal fluorescence microscopy images of P(M)-helical CA/D-$pA_{20}$ fibers before (I) and after (II) UV irradiation. (**C**) CD spectra of P(M)-helical CA/D-$pA_{20}$ fibers before and after UV irradiation. (**D**) Statistical analysis of CD intensity at 265 nm for P(M)-helical CA/D-$pA_{20}$ fibers before and after UV irradiation (N = 10).

**Table S3.** Kinetic constants of catalyzed $H_2O_2$ oxidation of D- and L-DOPA by hemin/G-quadruplex-modified M-helical fibers.

| Substrate | $[E]$ ($\mu M$) | $K_M$ ($\mu M$) | $V_{max}$ ($\mu M\ min^{-1}$) | $K_{cat}$ ($min^{-1}$) | $K_{cat}/K_M$ ($\mu M^{-1}\ min^{-1}$) |
|---|---|---|---|---|---|
| D-DOPA | 0.98 μM | 7.33 | 7.06 | 7.23 | 0.99 |
| L-DOPA | 0.98 μM | 7.62 | 4.46 | 4.57 | 0.60 |

$[E]$ is the concentration of hemin/G-quadruplex. $K_M$ is the Michaelis constant, $V_{max}$ is the maximal reaction velocity and $K_{cat}$ is the catalytic constant, where $K_{cat} = V_{max}/[E]$ and the $K_{cat}/K_M$ value indicated the catalytic efficiency of the hemin/G-quadruplex-modified helical fibers.

**Table S4.** Kinetic constants of catalyzed $H_2O_2$ oxidation of D- and L-DOPA by hemin/G-quadruplex-modified P-helical fibers.

| Substrate | $[E]$ ($\mu M$) | $K_m$ ($\mu M$) | $V_{max}$ ($\mu M\ min^{-1}$) | $K_{cat}$ ($min^{-1}$) | $K_{cat}/K_m$ ($\mu M^{-1}\ min^{-1}$) |
|---|---|---|---|---|---|
| D-DOPA | 0.97 μM | 9.92 | 5.30 | 5.46 | 0.55 |
| L-DOPA | 0.97 μM | 8.39 | 8.23 | 8.48 | 1.01 |

$[E]$ is the concentration of hemin/G-quadruplex. $K_M$ is the Michaelis constant, $V_{max}$ is the maximal reaction velocity and $K_{cat}$ is the catalytic constant, where $K_{cat} = V_{max}/[E]$ and the $K_{cat}/K_M$ value indicated the catalytic efficiency of the hemin/G-quadruplex-modified helical fibers.

**Table S5.** Kinetic constants of catalyzed $H_2O_2$ oxidation of D- and L-DOPA by $Cu^{2+}$/bpy-functionalized M-helical fibers.

| Substrate | $[E]$ ($\mu M$) | $K_M$ ($\mu M$) | $V_{max}$ ($\mu M\ min^{-1}$) | $K_{cat}$ ($min^{-1}$) | $K_{cat}/K_M$ ($\mu M^{-1}\ min^{-1}$) |
|---|---|---|---|---|---|
| D-DOPA | 7.76 μM | 11.51 | 2.37 | 0.31 | 0.03 |
| L-DOPA | 7.76 μM | 9.36 | 3.57 | 0.46 | 0.05 |

$[E]$ is the concentration of $Cu^{2+}$/bpy. $K_M$ is the Michaelis constant, $V_{max}$ is the maximal reaction velocity and $K_{cat}$ is the catalytic constant, where $K_{cat} = V_{max}/[E]$ and the $K_{cat}/K_M$ value indicated the catalytic efficiency of the $Cu^{2+}$/bpy functionalized helical fibers.

**Table S6.** Kinetic constants of catalyzed $H_2O_2$ oxidation of D- and L-DOPA by $Cu^{2+}$/bpy-functionalized P-helical fibers.

| Substrate | $[E]$ ($\mu M$) | $K_M$ ($\mu M$) | $V_{max}$ ($\mu M\ min^{-1}$) | $K_{cat}$ ($min^{-1}$) | $K_{cat}/K_M$ ($\mu M^{-1}\ min^{-1}$) |
|---|---|---|---|---|---|
| D-DOPA | 7.15 μM | 9.72 | 3.88 | 0.54 | 0.06 |
| L-DOPA | 7.15 μM | 13.59 | 2.44 | 0.34 | 0.03 |

$[E]$ is the concentration of $Cu^{2+}$/bpy. $K_M$ is the Michaelis constant, $V_{max}$ is the maximal reaction velocity and $K_{cat}$ is the catalytic constant, where $K_{cat} = V_{max}/[E]$ and the $K_{cat}/K_M$ value indicated the catalytic efficiency of the $Cu^{2+}$/bpy functionalized helical fibers.
